# A method to detect and map segregation distorters in humans

**DOI:** 10.64898/2026.12.02.770840

**Authors:** James G. Baldwin-Brown, Kenneth I. Aston, Nitin Phadnis

## Abstract

Segregation distorters, selfish genes that bias Mendelian segregation in their favor, are powerful forces in evolution. Segregation distorters have been discovered in many taxa by counting offspring in crosses. This method is not easily applicable to humans because humans have few children. The lack of a convenient test for non-Mendelian segregation is a key bottleneck in determining whether active distorters exist in humans. Here, we developed a method, *distortionfinder*, for identifying distortion in human males through direct genotyping of semen samples. We used Affymetrix genotyping arrays, low- and high-coverage Illumina sequencing, and simulations to test if *distortionfinder* can detect distorters. We show that this approach works on both sex chromosomes and autosomes and can simultaneously map a distorting locus to approximately one megabase. Our approach is both sensitive enough to detect moderately strong distortion, and cheap enough to be deployed at scale. Our approach enables systematic surveys to determine whether active distorters exist in humans.

## Introduction

Segregation distorters are selfish genes that bias Mendelian segregation in their favor by manipulating gametogenesis, often by destroying gametes that carry competing chromosomes (Sandler and Novitski 1957; Lyttle 1991; Lindholm et al. 2016; Kozielska et al. 2009). Individuals that carry a segregation distorter often suffer reduced fertility due to gamete killing or linked deleterious alleles. Despite these fitness costs, segregation distorters can spread or persist in natural populations, and many species carry active distorters (Burt and Trivers 2006). Although segregation distorters have been serendipitously discovered across diverse taxa, the methods used to detect distorters in other species are not easily applicable to humans. The lack of a convenient test for non-Mendelian segregation remains a bottleneck in determining whether active distorters exist in humans.

Several indirect lines of evidence suggest that distorters may exist undetected in humans. First, analyses of genotyping data from trios found some loci that are transmitted in a non-Mendelian fashion (Zöllner et al. 2004). Although many of these loci were later shown to be false positives, a few other loci remain convincing examples of distortion with unknown mechanisms (Meyer et al. 2012). Second, a recent study found strong clustering of sexes within families, indicating the presence of heritable variation in sex ratios in humans consistent with sex-chromosome segregation distortion (Wang et al. 2025). Third, unusual patterns of ancient haplotypes on the *X*-chromosome and the rapid expansion of the FT haplotype on the *Y*-chromosome in humans have been proposed to be driven by segregation distorters (Skov et al. 2023; Hallast et al. 2021). Fourth, an arms race between distorters and suppressors is expected to produce a signature of recurrent positive selection in germline expressed genes. Indeed, several genes involved in male meiosis in humans are known to evolve rapidly under recurrent positive selection, which is best explained by an arms race with selfish elements (Cooper et al. 2019). Finally, segregation distorters are known in mice, including a system where divergence in copy number of ampliconic genes *Slx* & *Sly* causes sex ratio distortion (Cocquet et al. 2012; Baird et al. 2023; Arlt et al. 2025; Campbell and Heitzmann 2025). Similar ampliconic genes exist in humans as well, indicating that similar substrates for distortion exist in human genomes (Kruger et al. 2019, Ye et al. 2018, Bhowmick & Takahata 2018, Lucotte et al. 2018, Vegesna et al. 2019). Although indirect, these lines of evidence together suggest that segregation distorters may exist undetected in humans.

The most common way to detect segregation distorters is by measuring the segregation ratios of alleles among the offspring of a cross. Distorted segregation ratios have been observed this way in eukaryotes from mice to monkeyflowers (Sturtevant and Dobzhansky 1936; Hickey and Craig 1966; Chanter and Owen 1972; Owen 1974; Smith 1975; Fredga et al. 1977; Turner and Perkins 1979; Lyon 2003; Fishman et al. 2008; Matsuda et al. 2011; Alcaide et al. 2012). Many of these have been studied at the genetic and mechanistic level, such as the *t*-locus in mice (Braden 1958; Erickson 1973; Katz, Erickson, and Nathanson 1979; Olds-Clarke and Carey 1978), *SD* in *Drosophila melanogaster* (Sandler et al. 1959; Hawley 2001; Larracuente and Presgraves 2012), and *SR* in *Drosophila pseudoobscura* (Sturtevant and Dobzhansky 1936; Novitski et al. 1965; Policansky and Ellison 1970; Fuller et al. 2019; Larner et al. 2019). Unfortunately, human families are too small to detect distorters by counting offspring.

One way to side-step the small family problem is to count gametes rather than progeny (Corbett-Detig et al. 2015, 2019). Two previous studies have used this approach in humans. One study used single sperm sequencing data to analyze 31,228 sperm from 20 males (Bell et al. 2020), and another analyzed 41,149 sperm from 25 males (Carioscia et al. 2022). In these small-scale studies, all loci showed Mendelian segregation. Systematic large-scale surveys are necessary to detect distorters because they are often found at low frequencies. While single sperm sequencing is a powerful method, it remains too expensive for such large-scale studies.

An alternative to single sperm sequencing is pooled sperm sequencing, a cheaper alternative for counting alleles among gametes. This approach has been used with pollen from hybrids between *Arabidopsis lyrata* and *A. helleri* and with sperm from hybrid males between *Mus musculus domesticus and M. m. castaneus* (Corbett-Detig et al. 2015, 2019). The former study identified a new distorter in *Arabidopsis*. This pooled sperm sequencing approach, however, suffers a major limitation when applied to humans: estimating allele frequency from pooled gamete sequencing requires knowledge of both maternal and paternal alleles. In humans, this need for phase information from trios of parents and offspring is restrictive.

Here, we developed a phasing-free method to detect non-Mendelian segregation in humans using only sperm samples. *distortionfinder* simultaneously scans the whole genome for skewed segregation ratios and maps the distorting locus. This method can use data from inexpensive genotyping arrays or low coverage Illumina sequencing. This method may enable large scale surveys for active segregation distorters in humans.

## Results

We designed a test that directly detects non-Mendelian segregation in human sperm without using external information such as pedigrees or phasing. We designed this test to use Affymetrix array data or low coverage Illumina sequencing from human sperm samples. We estimated allele frequencies from these data using separate statistical approaches for autosomal distorters and sex chromosome-linked distorters. We also used high coverage sperm sequencing data to measure the accuracy of allele frequency estimation.

### Detecting distortion using Affymetrix arrays

Non-Mendelian segregation should produce a deviation from the expected 50:50 ratio between the two alleles at heterozygous sites. Because Affymetrix arrays are among the cheapest ways of acquiring genetic data, we asked whether allele frequency information could be extracted from raw probe intensity data. At each locus, the array has an “A” and a “B” probe, each of which measures the representation of one of two known alleles at that locus. One challenge with this approach is that probe sensitivities can appear unequal even with equal alleles present in the DNA sample. To model these probe sensitivity biases, we first generated array data from blood samples where each allele is expected to be present in equal proportions. We built a linear model using these data from blood samples to characterize the expected proportion of intensities of “A” and “B” probes at heterozygous sites. This model is then used to test for distortion in unrelated sperm samples.

To test our ability to identify autosomal distortion, we mixed blood-derived DNA from two individuals in the following ratios: 50:50, 51:49, 52:48, 54:46, and 58:42. We performed these analyses with three different pairs of individuals. These proportional mixes of blood-derived DNA from different males should produce a signal similar to a distorter. In this test, we use data from loci where the two individuals are each homozygous and carry different alleles. We could reliably detect biases in samples mixed at 58:42 ratios using raw probe intensity data. Raw array data thus contains information that detect autosomal distortion at a strength of at least 8% (Fig. 1a, Sup. Figs. 1, 2).

**Figure 1.**
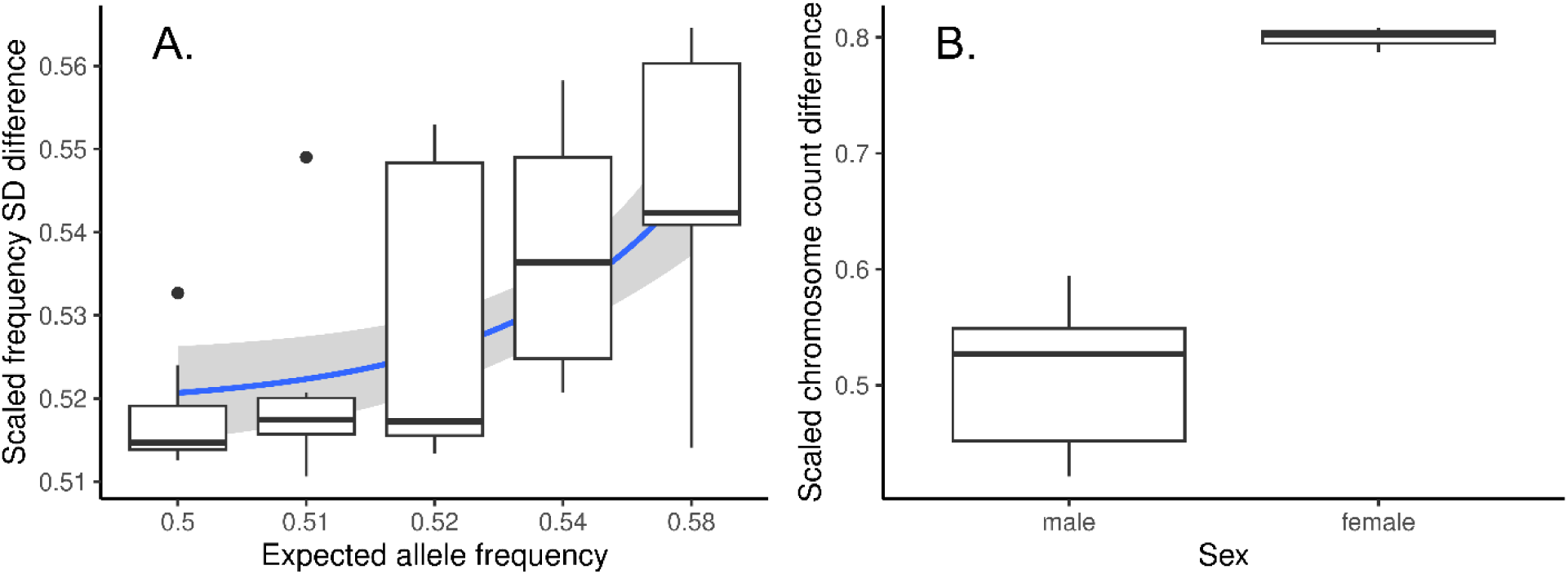
**A. *distortionfinder* detects autosomal distorters in genotyping arrays.** Results of the blood ratio experiment. DNA from male blood samples has been mixed in ratios of 50:50, 51:49, 52:48, 54:46, and 58:42. This plot shows the estimated degree of distortion from *distortionfinder* (Y) compared to the actual degree of distortion (X). As expected, the estimated degree of distortion is higher when true distortion is higher, showing that this method can identify distorting chromosomes with as little as 4-8% distortion. The blue line shows the line of best fit for these data, made exponential (y ∼ 2^x^) to match the scaling in the plot. Due to the large amount of genotyping data, nearly all samples are significantly diverged from expectations. **B. *distortionfinder* identifies outliers (females) easily in a test for X chromosome distortion using genotyping arrays.** All sequenced samples are presented here, with positive controls for *X*-chromosome distortion (female blood samples) contrasted with all other blood samples. The scaled intensity mean difference (the estimated degree of distortion) shows the difference in mean intensity on the *X* from expectations, scaled so that a difference of 1.0 should in theory indicate perfect distortion. In practice, this scaling is only approximate. Still, the female samples are significantly different from the male blood samples by a t-test and are easily distinguishable by eye.

**Figure 2:**
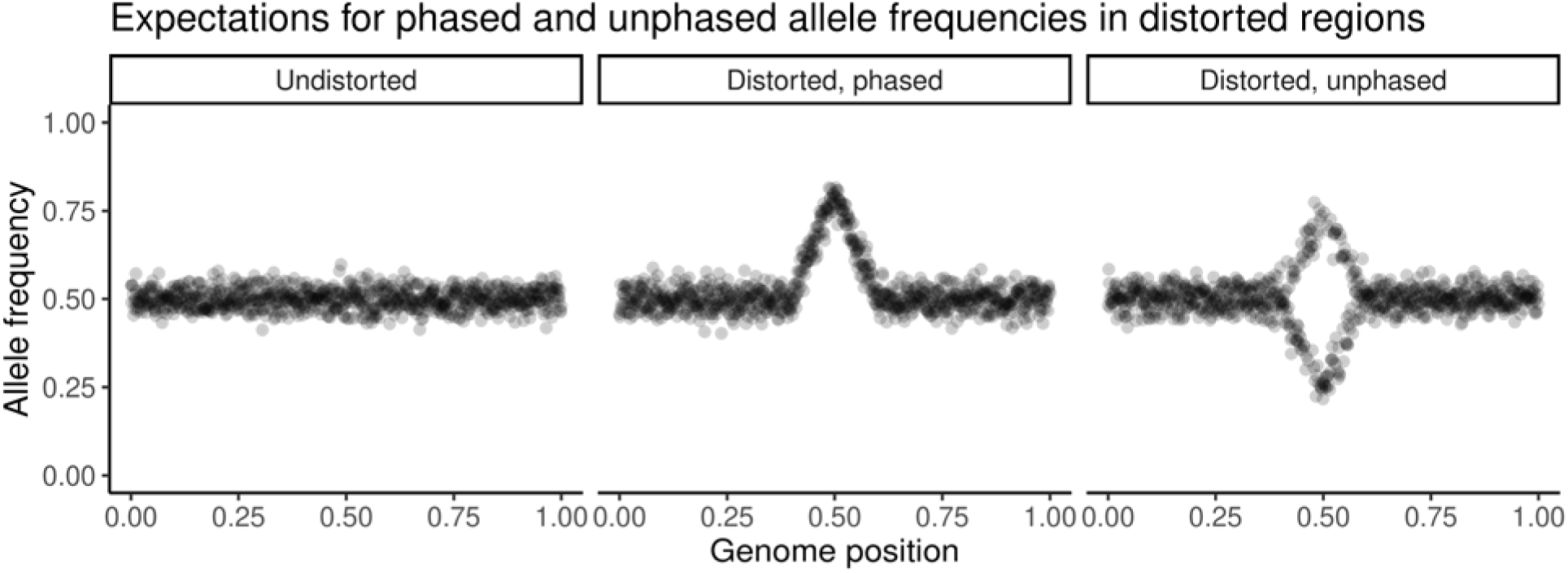
Distortionfinder can detect distorters without genotyping parents by using an *f*-test for difference in allele frequency variance. A mock-up of expectations for the signal of autosomal allele frequency distortion in three scenarios: (1) undistorted, (2) distorted and phased, and (3) distorted and unphased. At heterozygous sites, undistorted samples should have allele frequencies of 50%, but distorted heterozygous sites can have either high or low frequencies, depending on which allele frequency is tracked. If alleles are phased such that all alleles on a single haplotype are tracked together, all allele frequencies around the distorter should increase. Phased distorters can be found with a t-test, but unphased, distorted samples will have allele frequencies increased or decreased by the distorter in equal measure, with the average allele frequency still at 50%. Thus, in unphased samples a t-test for deviation from the 50% allele frequency will not actually detect distorters because distorters still produce 50% allele frequencies on average. Unphased distorters will create an increase in variance, however, that can be detected by an f-test.

We then used array data from 252 sperm samples to test for autosomal distortion (Table 1). Typically, a *t* test to identify differences in mean allele frequencies requires haplotype phase information. To side-step the need to phase haplotypes, we instead used an *f* test to identify larger-than-expected variance in allele frequency (Fig. 2). We observed many statistically significant deviations from expectations (7,889 or 96.9% of 8,142 tested chromosomes significant post-FDR). However, the estimated effect of distortion in these individuals (1.76% on average) was below our detection threshold (8% distortion). We also tested matched blood samples from the same males. Here, we found similar small deviations from expectation in blood samples as well. We, thus, did not find reliable evidence of autosomal distortion in these 252 sperm samples.

**Table 1.** Genotyping and sequencing performed.

|  | Number |
|---|---|
| *Genotyping* |  |
| Sperm only | 192 |
| Blood & sperm | 60 |
| Female, blood only | 3 |
| Blood DNA mixtures | 45 |
| *Total genotyped* | 300 |
| *Illumina* |  |
| Sperm only | 10 |
| Blood & sperm | 10 |
| *Total genotyped* | 20 |

### Detecting sex chromosome distortion requires read coverage bias correction

The autosomal distortion test above compares the frequency of two alleles at the same locus on homologous chromosomes. Because males carry only one *X*-chromosome, the same approach does not apply to sex chromosomes. A further challenge is that there are few probes available to accurately measure *Y*-chromosome representation. We therefore designed a test for sex chromosome distortion where we compare the representation of the *X*-chromosome to autosomes. Here we expect *X*-chromosome representation to be about half that of autosomes.

As with the autosomal distortion test, we first built a linear model using data from blood samples to build an expectation of the representation of the *X*-chromosome. We then used a two-sided *t* test to determine if the *X*-chromosome is over- or underrepresented compared to our expectation. We first analyzed blood samples from males and females to determine if we could distinguish representation of the *X*-chromosome when it is present as one or two copies. These tests showed a clear signal of increased representation of the *X*-chromosome in females relative to males (Fig. 1b, Sup. Figs. 3, 4). These tests show that strong sex distortion should be detectable if it is present. We next applied the sex distortion test to the same 252 sperm samples tested above for autosomal distortion. This test identified numerous cases of underrepresentation of the *X*-chromosome (Sup. Fig. 5).

Further inspection showed that the apparent *X*-chromosome underrepresentation in these samples arises, at least in part, from a systematic under-representation of high-GC-content chromosomes in many samples (see supplementary materials). Because the *X*-chromosome has high GC content, this systematic bias leads to its under-representation in many samples. This was true in not only our samples, but other published data such as those from the 1000 genomes project and from mouse and yeast data (Auton et al. 2015; Keane et al. 2011; Doran et al. 2016; Basile et al. 2021) (Sup. Fig. 6, 7). We therefore designed an updated version of the sex distortion test where we correct for this bias (see Methods). Even after this correction, most samples were significantly deviated from expectations (353 of 354 significant post-FDR without GC correction, 352 of 354 significant post-FDR with GC correction). This is likely due to the tendency for large amounts of genomic data to produce significant results even from small measurement biases. As with the autosomal tests above, these statistically significant deviations from expectations for the *X*-chromosome were small and were also present in blood samples. These deviations therefore are not reliable evidence for distortion. This *X*-chromosome distortion test is sensitive to biases in the input data and, therefore, only strong distortion can be detected by this approach.

### Detecting distortion using Illumina sequencing

Unlike array data which provides probe intensities, Illumina data provides counts of reads at a locus. To detect autosomal distortion using Illumina data, we measured the proportion of reference to alternative allele counts at each locus. To detect sex chromosome distortion, we compare the read coverage of the *X*-chromosome to autosomes.

We first inspected our Illumina data for the systematic under-representation of high-GC-content chromosomes that we discovered in the array data. Surprisingly, we found that the same bias exists in the Illumina sequencing data (Sup. Fig. 6, 7). The presence of the same bias in both Illumina and Affymetrix data suggests its origin in the DNA samples. For any given individual’s tissue in our analyses, DNA was extracted only once and then used for both Illumina and Affymetrix data. Since both the DNA extraction and the bias are shared between the two data types, we speculate that this bias originates during DNA extraction.

Having adapted our methods to Illumina data, we then re-ran our models on blood samples to build expectations for allele frequency and coverage at each locus, then tested each Illumina-sequenced sperm sample for evidence of distortion. As with the array-based tests above, these analyses uncovered many statistically significant deviations from expectations for the *X*-chromosome, but these deviations were small and were also present in blood samples. We, therefore, found no reliable evidence of autosomal or sex-chromosome distortion in these 252 samples.

### Mapping of putative distorting loci

*Distortionfinder* can find distortion even with relatively low-powered tests such as the *f-*test because it takes advantage of the correlation in allele frequency between linked alleles. This linkage information both increases the power of the test and helps prevent false positives: (Meyer et al. 2012) showed that putative distorting loci in previous pedigree studies were best explained by genotyping errors because linked loci did not show the same signature of distortion.

Taking linkage into account also allows sliding window analyses to map distorting loci. Only one round of recombination occurs during gamete production in humans. Any distorting locus is expected to produce a strong signal of allele frequency deviation at that locus, and this signal should decay linearly with recombination distance up to 50 centimorgans (similar to linkage disequilibrium decay). We do not model the recombination process here but instead apply a simple sliding window approach to combine the signals from linked loci. To estimate the mapping resolution of putative distorters, we simulated 2X Illumina sequencing on a distorter-carrying autosome. A 500kb sliding window (step size 10kb) provides a median mapping resolution of 5MB. Increasing sequencing coverage to 50X can improve the mapping resolution to 1Mb (Sup. Fig. 8, Table 2). *Distortionfinder* thus can not only detect the presence of a distorter but can also simultaneously map its location.

**Table 2.** Resolution of autosomal distorter localization with 50X Illumina sequencing (based on 10 simulations).

| Window size (bp) | Median distance from actual to estimated distorter (bp) |
|---|---|
| 10,000 | 1,560,207 |
| 100,000 | 1,064,733 |
| 500,000 | 541,899 |
| 1,000,000 | 463,097 |

### Robustness of *Distortionfinder* to Illumina coverage

*Distortionfinder* works by estimating allele frequencies, which should be more accurate with higher sequencing coverage. Our simulations of unbiased sequencing data indicates that at 2X coverage *distortionfinder* has 100% power to detect autosomal distortion of 16%, but at 50X of Illumina sequencing, *distortionfinder* has 98% power to detect autosomal distortion of 1% (Table 3; Materials and Methods). Although these simulations assume ideal unbiased sequencing data, real sequencing data often carry biases. To determine whether more coverage would improve the accuracy of *Distortionfinder*’s allele frequency estimates, we used publicly available high-coverage Illumina sequencing data from 26 sperm samples and 26 matched blood samples with an average coverage of 254X per sample (Yang et al. 2020; Breuss et al. 2020; Yang et al. 2021, 2023).

**Table 3:** Simulation-derived power to detect distortion.

| Distortion | Sex chromosome power (2X Illumina) | Autosome power (2X Illumina) | Sex chromosome power (50X Illumina) | Autosome power (50X Illumina) |
|---|---|---|---|---|
| 0 | 0.12 | 0.03 | 0.11 | 0.03 |
| 0.01 | 0.74 | 0.05 | 1 | 0.29 |
| 0.02 | 0.99 | 0.05 | 1 | 0.98 |
| 0.04 | 1 | 0.08 | 1 | 1 |
| 0.08 | 1 | 0.43 | 1 | 1 |
| 0.16 | 1 | 1 | 1 | 1 |
| 0.32 | 1 | 1 | 1 | 1 |
| 0.5 | 1 | 1 | 1 | 1 |

Although these 26 high-coverage samples did not have reliable evidence of distortion (Sup. Fig. 9, 10), they allowed us to measure the variation in allele frequency estimates in these real data. If Illumina data could measure allele frequency without bias, we would expect the allele frequency coefficient of variation (COV; the standard deviation divided by the mean) to approach zero as coverage approaches infinity. Despite the increased coverage in these sample, however, the allele frequency COV remains largely unchanged across the three approaches of array (0.012), low coverage Illumina (0.013), and high coverage Illumina (0.011) (Sup. Table 1). This indicates that the limiting factors with allele frequency estimation arise from systematic biases from sample to sample rather than stochastic variation in sequencing coverage.

Together, these results show that the identification of distorters in human populations may be possible using microarrays or low-coverage Illumina sequencing of large numbers of sperm samples. The major limitation for identifying strong distorters is the number of subjects assayed, while the major limitation for identifying weak distorters is bias in allele representation, which can perhaps be mitigated by replication. We suggest a strategy of first using arrays or 2X Illumina sequencing to rapidly screen large numbers of samples for candidates. These candidate distorting samples can then be more deeply analyzed with high coverage sequencing and cytology to confirm, map, and characterize putative distorters.

## Discussion

Determining whether active segregation distorters exist in human populations remains surprisingly challenging. Previous methods relied on complicated pedigree analyses or small-scale single sperm sequencing studies. Our approach provides a scalable and sensitive test to directly detect non-Mendelian patterns of transmission in human sperm without using any phasing information. The cheap array and low coverage Illumina sequencing approaches allow for a rapid initial screening of many sperm samples to identify those that carry putative signals of distortion. Samples that appear promising in the initial screen can be followed up with higher coverage sequencing with replicates, where *distortionfinder* can simultaneously identify and map the distorting locus. Such samples can also be analyzed cytologically using allele-specific FISH probes to verify whether two alternative alleles are present in unequal proportions among sperm. Applying this approach at scale may help address whether segregation distorters exist in humans.

Our method can detect even weak autosomal distortion because *distortionfinder* makes a simple comparison of the relative representation of two alleles on homologous chromosomes. Because there are few unique loci on the *Y*-chromosome that can be directly compared to those on the *X*-chromosome, this same approach cannot be reliably used to measure the relative abundance of the *X* versus *Y* chromosomes. Instead, we measure the relative abundance of the *X*-chromosome to autosomes to infer *X*- or *Y*-distortion. This approach, however, is confounded by uneven read coverage across individual autosomes. Although the origins of under-representation of GC-rich chromosomes remain unclear, correcting for this bias allows for the detection of sex-chromosome distortion. Future refinements may allow for a more sensitive test through a direct comparison of the relative abundance of *X*- versus *Y*-chromosomes.

The absence of evidence for distortion in our small-scale survey does not mean that distorters are absent in humans. We note at least four limitations to our approach to detecting distorters in humans. First, even weak segregation distorters, ones that only slightly bias segregation in their favor, are a strong force in shaping the evolution of genomes and species. Many known active distorters are strong distorters. For example, the *SD* locus in *Drosophila melanogaster*, produces distorted offspring ratios ranging from 71% to 100% (Sandler and Golic 1985). *distortionfinder* can easily detect such strong distorters but can struggle to detect weak distorters. Second, distorters may go to fixation, get suppressed, or stay active as a polymorphism within a species (Carvalho and Vaz 1999; Hall 2004). Distorters that have gone to fixation or are locally suppressed are detected in model systems through crosses with naïve populations or closely related species. Although such distorters can have a profound influence on our evolutionary history and biology, it is not possible to detect such distorters in humans, and any analyses are restricted to finding active unsuppressed distorters segregating as polymorphisms. Third, our current approach can only detect distorters that destroy rival cells. Many known distorters do work this way (Larracuente and Presgraves 2012; Fuller et al. 2019; Larner et al. 2019; Jaenike 2001; Policansky and Ellison 1970), but some distorters prevent fertilization by rival sperm without destroying them. For example, the mouse *t*-locus (Braden 1958; Erickson 1973; Katz, Erickson, and Nathanson 1979; Olds-Clarke and Carey 1978) reduces the swimming and fertilization capability of rival sperm. All such distorters would be invisible to *distortionfinder* as applied here, but could be found by applying *distortionfinder* to sperm separated by motility, swimming characteristics, or fertilization ability (Gupta and Kumar 2017; Knowlton et al. 2015; Samuel et al. 2018; Jafek et al. 2020; Huang et al. 2014; Cho et al. 2003; Sarbandi et al. 2021; Sharma et al. 2022; Baldwin-Brown et al. 2026). Fourth, the sperm samples used in our study are largely sourced from a single location in Utah and represent only a very small fraction of human diversity. With the study size here, we have a 99% chance to sample a distorter with a frequency of 1.1% in this population in Utah (Table 4). Sampling from geographically diverse human populations is more likely to reveal the presence of segregation distorters. Studies of segregation distorters in model systems show that distorters are often associated with chromosomal inversions (Charlesworth and Hartl 1978; Lyttle 1991). A survey of sperm samples from men carrying chromosomal inversions may prove particularly promising.

**Table 4.** Power to detect distorters of various frequencies in the population with a study size of 260 individuals.

| Power | Population frequency of distorter |
|---|---|
| 0.8 | 0.00617 |
| 0.85 | 0.00727 |
| 0.9 | 0.00881 |
| 0.95 | 0.01145 |
| 0.99 | 0.01755 |
| 0.999 | 0.02621 |

In summary, we have developed and tested a method for directly detecting distorters in human sperm samples using cheap genotyping methods. We show that mass genotyping of sperm samples is both practical and capable of not just detecting distortion but also mapping the genomic locations of distorters. Because our assay involves genotyping of sperm, sperm samples are naturally available for follow-up cytological studies on the nature and mechanisms of any detected distorters. While segregation distorters have been serendipitously discovered in other taxa, our method may enable systematic surveys to determine whether active distorters exist in humans.

## Acknowledgements

We acknowledge NIH grants R01GM141422 and R35GM156267 to NP for funding this research.

## Author contributions

Conceptualization, J.G.B., N.P., K.I; Methodology, J.G.B., N.P., K.I; Software, J.G.B.; Validation, J.G.B.; Formal analysis, J.G.B.; Investigation, J.G.B. and K.I.; Resources, N.P. and K.I..; Data curation, J.G.B.; Writing – original draft, J.G.B.; Writing – review & editing, J.G.B., N.P., and K.I.; Visualization, J.G.B.; Supervision, N.P.; Project administration, J.G.B., N.P..; Funding acquisition N.P.

## Materials and methods

### Data and code availability

All data generated from this experiment will be made available to the scientific community and the public where ethically possible. Sequence data is available through NCBI SRA accession PRJNA1036685, and genotyping array data is available through NCBI GEO accession GSE254947. All analysis scripts are available through GitHub at https://github.com/jgbaldwinbrown/jgbutils, https://github.com/jgbaldwinbrown/spstat, and https://github.com/jgbaldwinbrown/drivesim.

### Human participants

255 human subjects participated in this study. All identifying information has been removed from their data, and we do not present age, race, or other identifying information. 252 of the participants were male, and 3 were female. The large imbalance in the sex of the participants is due to the nature of the research – only individuals capable of producing sperm can be assayed for sperm-directed distortion. All participants were consenting adults that agreed to have their sperm and blood samples used as part of the routine operation of the University of Utah andrology clinic. See table 1 for more information.

### Experimental design

This experiment used a partially blocked design in which a control set of 60 males had both their blood and sperm genotyped, while the remaining 192 males had only their sperm genotyped. All samples were genotyped using an Affymetrix SNP chip, while a subset of 20 sperm samples and 10 blood samples were genotyped using Illumina sequencing.

### Isolation of DNA

DNA was isolated from both blood and sperm samples. DNA was extracted from blood samples using the Gentra Puregene Blood kit. DNA was extracted from sperm using the Qiagen DNEasy Blood & Tissue Kit.

### Array genotyping

All array genotyping was carried out on the Affymetrix Axiom PMRA EUR-population genotyping chip according to the standard protocol.

### High throughput sequencing

We used an Illumina HiSeq for all sequencing. Fragments were 350bp in length, and all sequencing was paired-end 125bp sequencing. The University of Utah genomics core prepared all sequencing libraries using the Illumina TruSeq DNA PCR-free kit (Illumina). We generated 111 gigabases of sequence data across 30 samples for a per-sample average coverage of 1.24X.

### Controls

Our positive controls for sex chromosome distortion were female blood samples. We genotyped three females using Affymetrix arrays and attempted to detect sex chromosome distorters in them. As females have two *X*-chromosomes, they appear highly distorted when compared with single-*X* male blood negative controls.

To test our ability to identify weak distorters in autosomes, we attempted to find distorters in a set of pooled blood samples. We quantified DNA from two individuals’ blood using a Qubit (Mardis and McCombie 2017), then mixed these blood DNA samples in a variety of ratios to produce an artificial distortion of alleles. We mixed DNA in 50:50, 49:51, 48:52, 46:54, 42:58 ratios. We made a mix of each ratio three times per pair, for a total of 3 pairs of individuals. True genomes are diploid, while these simulated distorted genomes are tetraploid. To fairly analyze these samples, we ran our analysis pipeline (described below) on only the polymorphisms that were homozygous in each source individual and different between the two individuals, thus simulating heterozygous, diploid loci. Although this decreases the number of loci that can be evaluated, this is a conservative test, as it reduces power rather than increasing it.

### Statistical Analysis

#### Data preparation

We processed Affymetrix chip data using the Axiom analysis suite version 2.0 (https://www.thermofisher.com/us/en/home/life-science/microarray-analysis/microarray-analysis-instruments-software-services/microarray-analysis-software/axiom-analysis-suite.html) with default settings for Axiom PMRA data. Of the 360 total samples we genotyped, 354 passed the Axiom analysis suite’s quality control. We aligned Illumina data with *bwa mem* (Li and Durbin 2009), then trimmed ends with *trimmomatic* (Bolger, Lohse, and Usadel 2014). We used *GATK*’s *haplotypecaller* (Van der Auwera et al. 2013) to identify polymorphic sites and call haplotypes in the Illumina data. Further analyses were performed using custom tools. All tools are available on GitHub (see section “Data Availability”).

Data from Yang et al. (Yang et al. 2021) is available on NCBI SRA in bioproject PRJNA588332. Alignment and SNP calling were performed with the Illumina Dragen aligner and GATK’s *haplotypecaller* (Behera et al. 2025).

#### Likelihood of having a distorter in the subject pool

A major limiting factor for finding a distorter by gamete sequencing is the number of individuals assayed. If distorters are rare, and we only check a few people for distorters, we probably will not find any. We wanted to quantify the likelihood that a study of a given size would detect a distorter. We used two methods to calculate the distorter frequency detectable given a study size and power threshold. First, we exactly calculated the probability *p* that at least one sampled individual carried a distorter, given a known study size *n* and a power *P*:

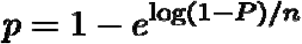

Next, we wrote a program to numerically calculate the same frequency directly from the binomial distribution supplied by python’s *scipy* package. Here, we began with an upper and lower bound for *p* and used a binomial search to identify the true *p* by calculating:

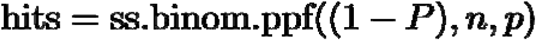

We then did a binary search to find the probability that at least one individual carries the distorter by either raising the lower bound for *p* or reducing the upper bound for *p* to the current guess depending on whether the number of expected hits is greater than or equal to 1. These two approaches yielded identical values within the limits of 64-bit floating point representation.

#### Preliminary statistical tests for distorters

To find distorters in gamete samples, we tested to see if allele frequencies at a locus in a sperm sample differed in some way from allele frequencies at the same locus in control (blood) samples. Before developing our full test for distorters (detailed below), we developed a simple test that, due to memory limitations, works only on small portions of the data. We tested the *X*-chromosome against autosomes to identify chromosome imbalance using a linear model approach combined with a t-test. Here, “intensity” refers to the sum of the log_2_-transformed raw intensity values for probes at a given genome location in a given sample. All intensity values were normalized to the mean and standard deviation of intensities produced by that probe pair in blood samples. For each sperm sample, we further normalized the data using a linear model of the form Intensity ∼ Sample + Tissue. Residual z-values from this model were tested for significance using a t-test, comparing a chromosome’s residuals to the values of all other loci in all control samples.

#### Statistical tests for distorters

We used a unified statistical approach for detecting distorters using two technologies (genotyping arrays vs. Illumina sequencing) and two types of distorters (sex chromosome vs. autosome), producing a total of four variants of our test for distorters. In all cases, we first normalize the data to account for a set of known biases, then use a classical statistical test to determine deviation from expected chromosome representation, using blood samples to set our expectations.

The only difference in our statistical approach when using different technologies (genotyping array vs. Illumina sequencing) was the value we used to quantify allele representation. With genotyping arrays, we used the intensity of a probe’s fluorescence signal as a proxy for allele representation. With Illumina sequencing, we used read counts for an allele at a locus (as reported by GATK’s haplotypecaller) as a proxy for allele representation.

The sex distorter and autosomal distorter tests differed because of fundamental differences in biology. First, sex chromosomes in males do not recombine, so unlike in autosomes, there is no way to identify where on the chromosome a sex distorter system resides. Thus, while the autosomal test was run in 1Mb windows to localize distorters, the sex chromosome test was not. Second, traditional tests for distorters measure allele frequencies. Males, however, have only one *X*-chromosome and one *Y*-chromosome, with little sequence in common and no SNPs to distinguish the frequency of the *X* from the *Y*. Further, few parts of the *Y* chromosome can be assayed at all due to the high repeat content on the *Y*. Thus, while we used differences in allele frequency to find distorters in autosomes, for sex chromosomes we measured the total amount of *X* chromosome representation in the data compared to autosome representation. Below, we will describe the autosomal and sex chromosome tests separately and highlight the differences between them.

#### Tests for sex chromosome distorters

We tested for sex chromosome distorters by finding whether the *X* chromosome was over- or under-represented compared to the autosomes. We will first describe the test with genotyping arrays, and then with Illumina sequencing. With genotyping arrays, we used the sum of the two probe intensities at each genotyped locus as a proxy for the representation of that locus in the genome. We then tested to see if the *X*-linked loci were overrepresented or underrepresented compared to expectations. Each probe in a genotyping array has a different affinity for its target. We control for differences in probe affinity by calculating the mean total intensity at each locus in our control (blood) samples, then normalizing by subtracting this locus-specific mean in all data. Then we normalize for differences in tissue (blood vs. sperm) using the entire dataset, on the assumption that most sperm samples do not contain distorters. We also normalize by sample, assuming that some samples will have a higher average chromosome representation than others due to differences in overall probe intensity or Illumina sequencing coverage. This normalization is equivalent to calculating residuals with the model:

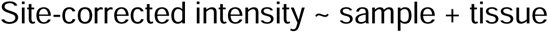

Where “sample” and “tissue” are categorical variables representing the genotyping run and the tissue type (blood vs. sperm). As noted in our results, we also identified a per-sample bias in chromosome representation correlated with the GC content of chromosomes. We corrected this bias by calculating a per-sample GC bias rate. This is the correlation of pre-corrected intensity (or coverage) values with per-chromosome GC content. We then correct for this using residual normalization as follows:

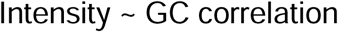

This gives the following full model:

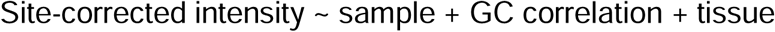

We attempted to run this residual normalization in R (R Core Team 2020), but found that the memory required was more than was practically available (>830Gb of memory for our analysis of total probe intensity), so we wrote a new program, *normalizer* (https://github.com/jgbaldwinbrown/jgbutils/tree/master/Distortion_2019/statistical_test/normalizer), that can perform linear model-based normalization on compressed files without reading the full file into memory.

Once the data is normalized, we perform a student’s *t* test (Student 1908) comparing the intensities of probes on the chromosome of interest (here, the *X* chromosome) in a sequencing sample of interest to the aggregate blood data for the same chromosome.

Although this breaks the equal-sample-sizes expectation of the *t* test, in our experience the test still discriminates well between positive and negative controls for distorters.

Because of the large quantity of data used in comparisons here, most comparisons are significant. In cases where almost all comparisons are significant because the dataset is so large that even small biases produce significant comparisons, it is often more informative to find outliers by effect size rather than significance. Thus, we also measure effect size by using the slope of a simple linear model comparing the original (unmodified) intensities to the expected relative intensity of the chromosomes, where autosomes have an expectation of 1 and sex chromosomes have an expectation of 0.5. Since all the normalization above is simple addition and subtraction, we can directly calculate the deviation from expectation in this 0.5-1 scale by finding the difference in mean intensity at a chromosome between a sample and the corresponding blood controls, then scaling it by the slope of the below linear model:

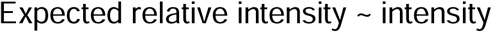

Finally, for the sake of presentation, we corrected our estimates of distortion in some figures to match known degrees of distortion from positive controls using a linear model as follows:

Expected chromosome representation ∼ mean difference from control

This reduces to: cr = m * ud + b = 3.505 * ud + 0.507

where cr is chromosome representation, ud is the difference in means, and m and b are the slope and intercept of the model.

The test of Illumina data was identical to the test of array data except for the method for calculating representation of each locus. We used the total Illumina coverage at a locus to measure representation of that locus in the genome. This coverage is normalized by the number of sequencing reads for the entire sample, then compared to the blood expectation just as in the array test.

#### Tests for autosomal distorters

For autosomal distorters, we tested across all heterozygous loci in a window whether the allele frequencies had a greater variance than the expectation established by blood samples. We first describe the procedure with Affymetrix arrays, then describe the differences in the Illumina test below. In the Affymetrix Axiom array, assayed loci are biallelic with alleles labeled “A” and “B”. We used the proportion of “A” allele intensity out of total intensity as a proxy for allele frequency with these arrays. We narrowed our test to only include heterozygous loci. At each heterozygous locus, we perform the same site-specific correction on allele frequency that we used with total intensity above. Then, we used *normalizer* to perform the following residual normalization:

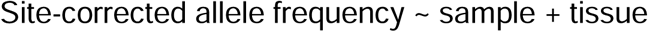

The samples used here are unphased; that is, we do not know which allele at a locus corresponds to the maternal copy of a chromosome, and which corresponds to the paternal copy. Because of this, in distorted regions, half of measured allele frequencies will rise, and half will fall (Fig. 2). This makes a *t*-test, which tests for differences in means, unable to distinguish between distorted and undistorted regions. We instead use an *f*-test to identify regions with increased variance relative to expectations. Early inspection of our data (not shown) showed large differences in variance between different genotyping batches, so before the f test, we perform z-transformation normalization (subtracting the mean and dividing by the variance) on a per-plate basis. Then, we perform an f test comparing variance in a 1Mb genomic window in a test sample to variance in the same window in the blood controls. Because the GC bias described above affects total representation of a chromosome, not allele frequency within it, the GC bias correction is not used here.

In addition to the f test, we also calculated the effect size of variance deviation, which here is simply the difference in standard deviation between test and control, scaled by a linear model that translates measured intensity or read count frequency to allele frequency as follows:

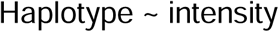

Where a haplotype of 0 indicates homozygosity for allele A, 1 indicates heterozygosity, and 2 indicates homozygosity for allele B.

Finally, as with sex distorters, we corrected our estimates of distortion in some figures to match known degrees of distortion from positive controls using a linear model as follows:

Expected allele frequency ∼ standard deviation difference from control

This reduces to: af = m * sdd + b = 0.964 * sdd + 0.531

where af is allele frequency, sdd is the difference in standard deviation, and m and b are the slope and intercept of the model.

With Illumina data, the only change to this approach was the way that we calculated allele frequency. We selected all biallelic, heterozygous sites and, at each locus, took the proportion of reference allele reads out of all reads as the allele frequency. We then followed the same procedure as above to test for a difference from the expected allele frequency variance.

#### Illumina tests for distorters

For Illumina data, we used the same approach but used SNP allele counts divided by total coverage as the input data for the autosomal model. For detecting sex distorters, we used the total coverage at a SNP as our proxy for chromosome representation. As with the microarray approach, we applied GC bias correction only for sex distortion.

#### Simulation of distorters

We used custom Go code to simulate distorters in genotyping samples. In each simulation, we generated 2 simulated chromosomes each containing 10000 heterozygous polymorphic loci, one of which carries a distorter. These chromosomes were 100Mb long in base pairs and 100cM long in linkage distance. Sex distorters were assumed to have perfect linkage as the X chromosome cannot recombine in males. We simulated a distortion percentage of 0%, 1%, 2%, 4%, 8%, 16%, 32%, 50%, or 100%. Each simulation was replicated 100 times. We simulated allele frequency in autosomal distorters by applying a binomial random draw to the expected allele ratio, using either 2X or 50X of Illumina sequencing coverage as *n* for the binomial draw. For sex chromosome coverage, we instead applied a random Poisson draw with either 2X or 50X of Illumina sequencing as the lambda value of the Poisson distribution. We then applied either the *t* test for sex distortion or the *f* test for allele frequency distortion as appropriate and calculated the ROC curves seen in supplementary figures 11–14.

#### Estimating resolution

We re-used the above simulation framework to estimate distortion finding resolution. We used custom Go code to produce simulations of distortion centered on a locus on a chromosome. This code generates a 100Mb simulated chromosome containing 10,000 heterozygous SNPs randomly distributed throughout the chromosome. The map length of the chromosome is 100cM. We then simulate the allele counts expected by 2X or 50X of Illumina sequencing using random Binomial sampling (for 50X: n = 50, p = 0.5). We choose a random, uniformly distributed point to carry the distorter and then distort all alleles according to their distance from the distorter, assuming the distorter has a strength of 30%. Distortion rate decays linearly with distance in centimorgans from the distorter, with the full 30% distortion at 0 cM and 0% distortion at 50cM and above. Each allele has a 50-50 chance of being in-phase with the distorter and so has an equal probability of being distorted up or down in frequency. We generated 10 such chromosomes and then ran distortionfinder’s autosomal distortion detector on them using several window sizes (10kb, 100kb, 500kb, and 1Mb). We then measured and reported the average distance from the highest-standard-deviation window to the simulated distorter as the resolution of the method. We applied this method only to the autosomal case, as sex chromosomes are non-recombining in males and should produce no discernable peak of distorted allele frequencies.

#### Alternate GC bias correction

In addition to the GC bias correction approach discussed above, we also attempted to adjust for GC bias using a simpler method: we chose a single autosome, chromosome 8, to compare to the representation of the *X*-chromosome (Sup. Fig. 15). We chose chromosome 8 because its GC bias is close to that of the *X*-chromosome (both are 40% GC). This approach has a disadvantage compared to the standard method in that it only uses one autosome instead of many for calculating the *X*-autosome ratio, but it also has an advantage in that the single autosome used is likely subject to the same biases as the *X*-chromosome, and thus no adjustment for the sample-specific GC bias is required (both *X* and 8 should be equally biased in each individual, balancing each other out).

## Supplementary Materials

### We must account for high GC bias in some samples

Any experimental design that allows for accurate detection of very weak distorters will necessarily also detect other systematic changes in chromosome representation. Our scan for distorters in sex chromosomes singles out individuals whose sperm have highly over- or under-represented *X*-chromosomes relative to the autosomes, with the baseline relationship set by blood samples. This test identified 15 samples with a consistent (Sup. Figs. 6, 16) pattern of overrepresentation of low-GC chromosomes at the expense of high-GC chromosomes. Because the *X*-chromosome has higher GC content than the average autosomal sequence, it and the *Y* appeared to be underrepresented in these samples. We hypothesize that this bias is caused by variability in high-GC DNA extraction efficiency, as the blood samples associated with the GC-biased sperm samples also showed some signal of GC bias (Sup. Fig. 16). We corrected for this GC bias by incorporating the overall GC bias as a component of the linear model described in the results, and all results reported here take this GC bias into account. The nature of the GC bias may depend on the DNA extraction method used in the study, though we do not find evidence for that here.

We also show that DNA sequences from other studies, such as the 1000 Genomes (Auton et a. 2015), have similar amounts of GC bias, though in the opposite direction (Sup. Fig. 16). Notably, different samples have different degrees of GC bias. While biases are always correlated with the GC content of chromosomes, the biases are relatively small in some samples, and larger in others (Sup. Fig. 6). This further supports the idea that DNA extraction is the cause of this bias: perhaps, in some extractions, high-GC chromosomes are more likely to survive DNA extraction.

### Supplementary tables

**Supplementary table 1:** Measures of sample-to-sample variation in the three genotyping methods show little difference in allele frequency estimation. We calculated the mean and standard deviation of allele frequency for all assayed sites for a given sample. We also measured the mean and standard deviation of the mean per-chromosome representation for each sample. We then present the coefficient of variation (standard deviation over mean) for each of these. High low coverage coverage

|  | Affymetrix | low coverage Illumina | high coverage Illumina |
| statistic |  |  |  |
|---|---|---|---|
| AF mean | 0.5531 | 0.409 | 0.5347 |
| AF pstdev | 0.0066 | 0.0054 | 0.0057 |
| Representation mean | 3413.463 | 4.7268 | 366.6573 |
| Representation pstdev | 24.9786 | 2.9279 | 123.796 |
| GC bias mean | 0.0712 | 0.0035 | 0.0141 |
| GC bias pstdev | 0.0207 | 0.0099 | 0.0274 |
| AF coefficient of variation | 0.0119 | 0.0131 | 0.0107 |
| Representation coefficient of variation | 0.0073 | 0.6194 | 0.3376 |
| GC bias coefficient of variation | 0.2907 | 2.8276 | 1.9394 |

### Supplementary figures

**Supplementary Figure 1.**
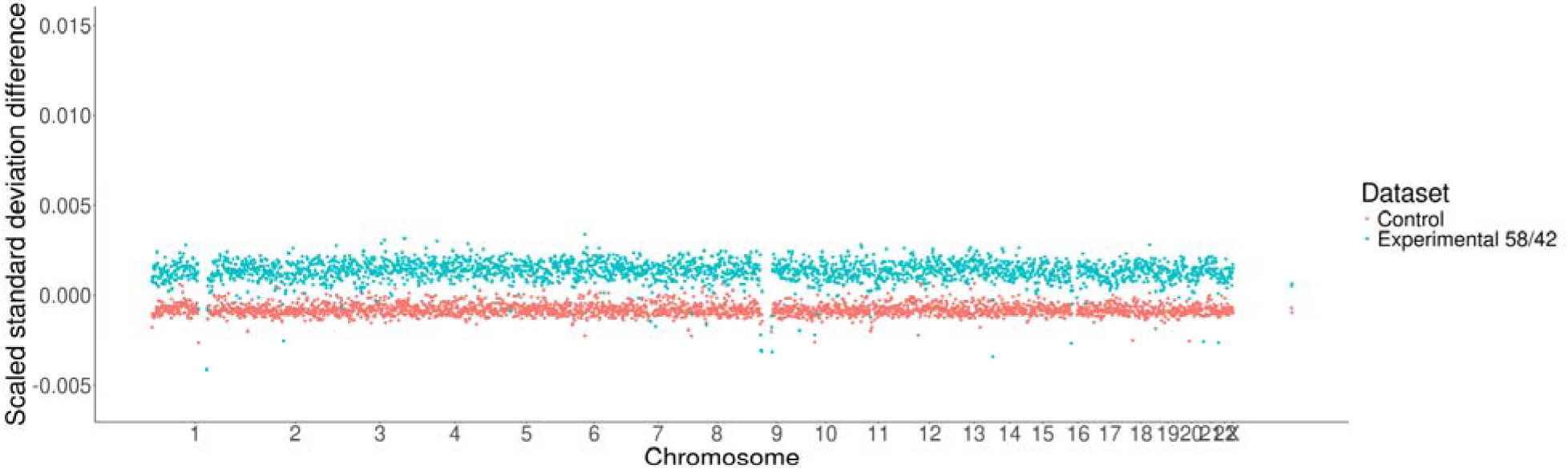
A positive control for 8% genome-wide distorters is easily distinguished by eye after normalization. The difference in standard deviations between a tested sperm sample and our panel of control blood samples. Standard deviation differences are calculated in 1Mb tiled windows across the genome. The plotted samples are a control blood DNA mixture (50:50 mixture of blood from male A and male B) and an experimental distorted blood DNA mixture (58:42 mixture of blood from male A and male B). As predicted, the 58:42 mixture shows an increase in variance in allele frequencies genome-wide, indicating distortion.

**Supplementary Figure 2.**
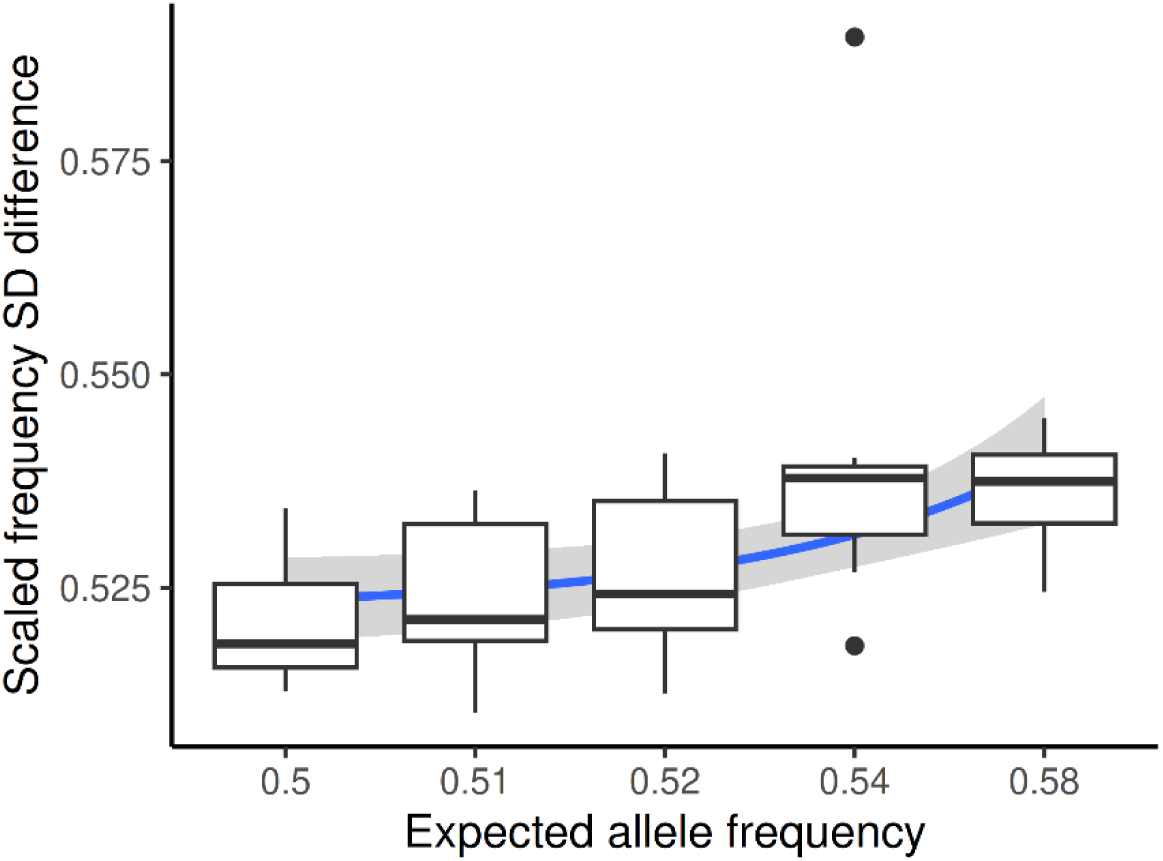
Distortionfinder can localize distorting sites to at least 1Mb resolution. Results of the blood ratio experiment in 1Mb sliding windows. DNA from male blood samples has been mixed in ratios of 50:50, 51:49, 52:48, 54:46, and 58:42. This plot shows the estimated degree of distortion (Y) compared to the actual degree of distortion (X). As expected, the estimated degree of distortion is higher when true distortion is higher, showing that this method can identify distorting chromosomes with as little as 4-8% distortion. The blue line shows the line of best fit for these data, made exponential (y ∼ 2^x^) to match the scaling in the plot. Due to the overwhelmingly large amount of genotyping data, all samples are significantly diverged from expectations.

**Supplementary Figure 3.**
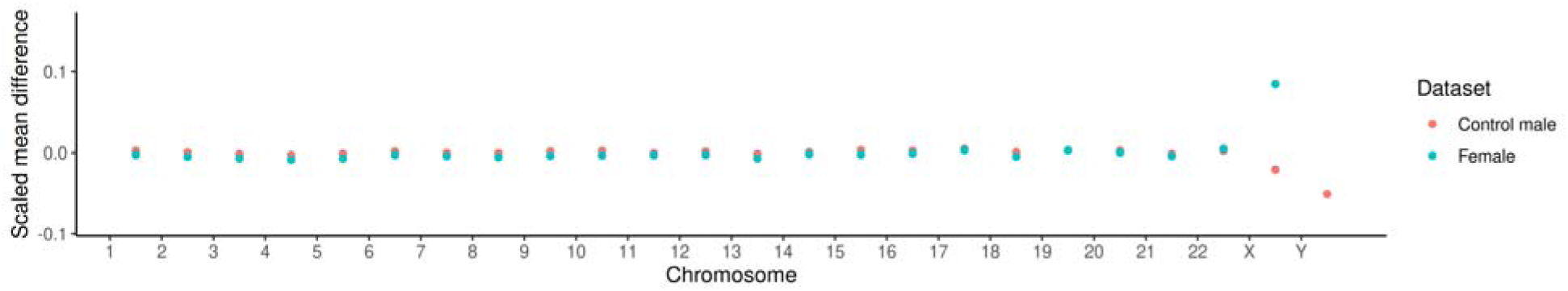
A positive control for 100% sex chromosome distortion is easily distinguished by eye after normalization. The difference in mean normalized intensity for each chromosome between a sample and our panel of control blood samples. The plotted samples are a negative control (male blood) and a positive control (female blood) for X chromosome overrepresentation. As expected, the scaled mean difference is near zero for all chromosomes except chromosomes *X* and *Y*. The *X*-chromosome is present in twice as many copies in the female, and is overrepresented, while the *Y*-chromosome is missing entirely from the female, and has a value so low it is off the plot’s scale (mean difference = −0.308).

**Supplementary Figure 4:**
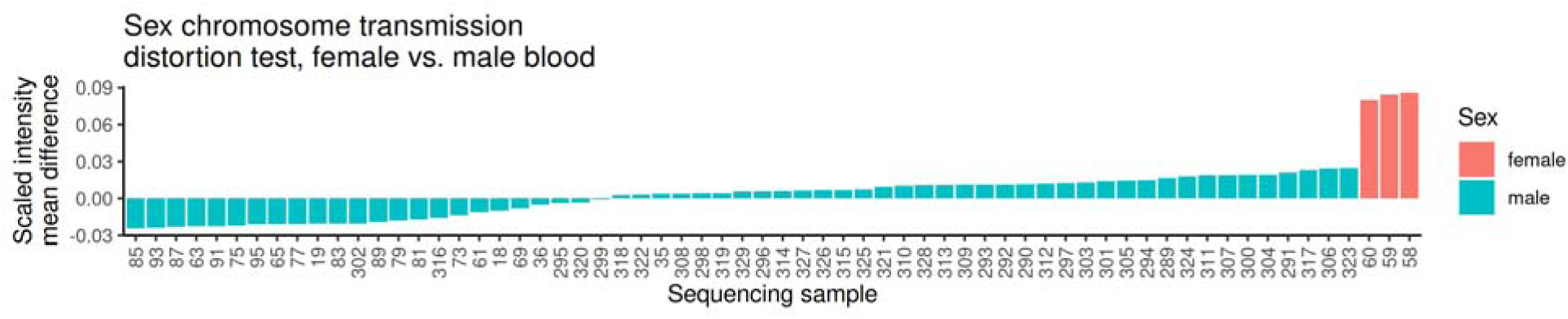
Positive controls for sex distortion (females) are easily distinguished by effect size. The effect size of distortion (here, the difference in mean intensity on the *X*-chromosome compared to control blood samples) is scaled here such that, in the absence of biases, a score of 0.5 should indicate perfect distortion of the *X*. Negative control (male blood) samples deviate minimally from expectations, while positive controls (female blood) are dramatically elevated.

**Supplementary figure 5.**
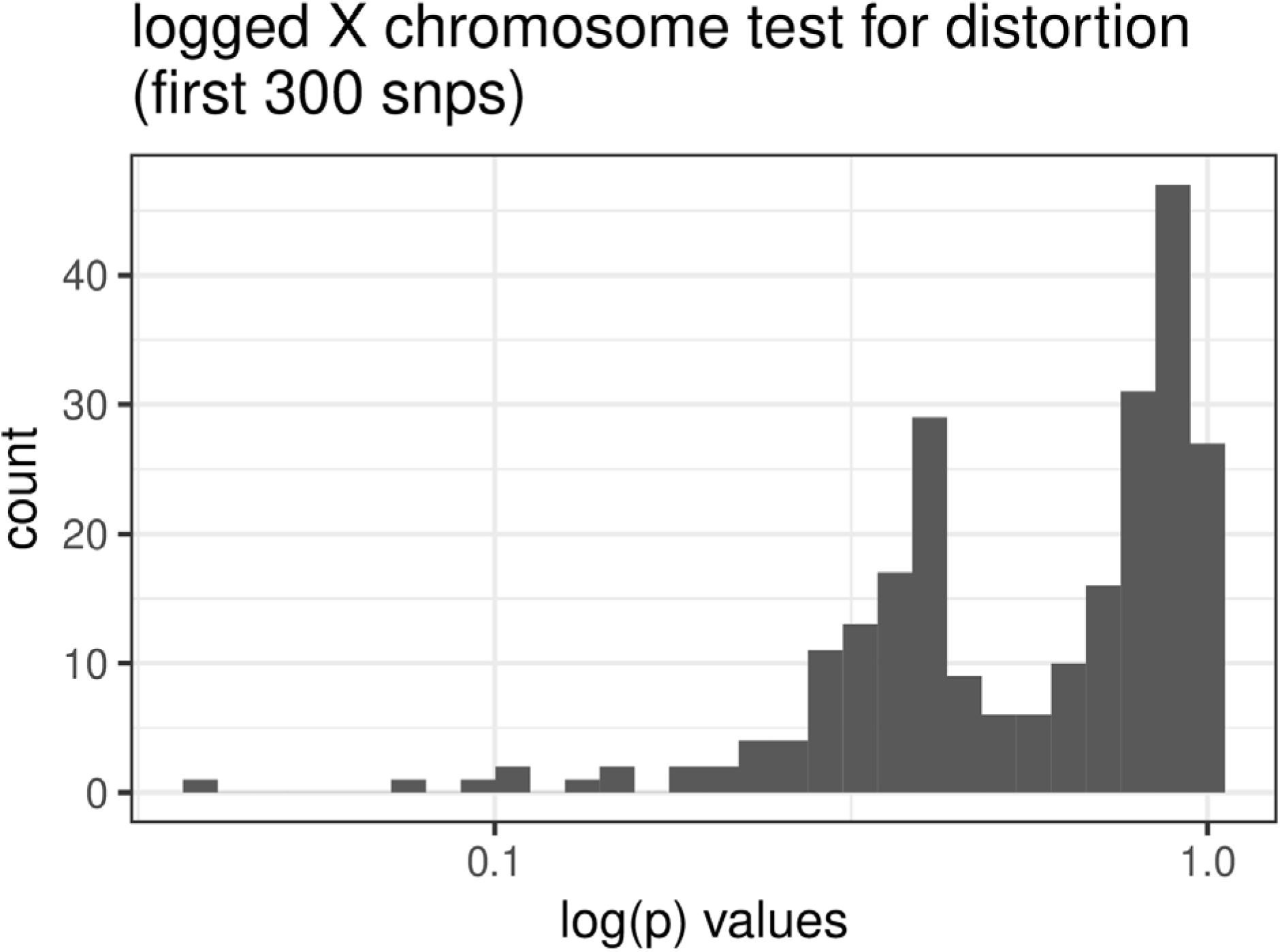
An early ANOVA seemed to indicate some X-distorters; these did not replicate with the complete analysis. Here, the X axis represents the log(p) values of the preliminary ANOVA test we describe in the Methods. This test, which could only be performed on a few hundred SNPs due to memory limitations, did not account for variable representation of GC biased chromosomes and was later discarded (see Sup. Fig. 6, 7).

**Supplementary Figure 6.**
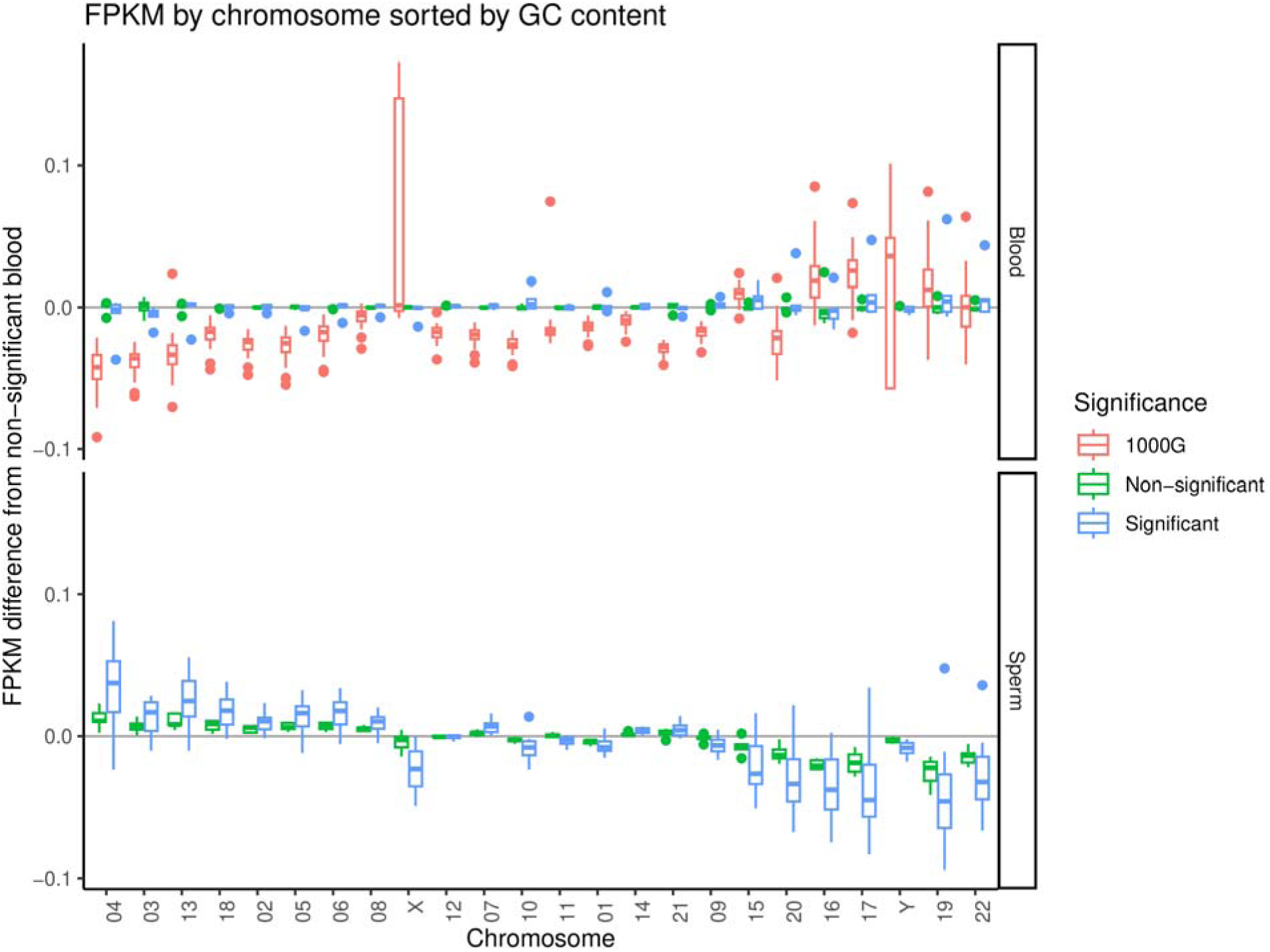
In rare individuals, High-GC chromosomes are overrepresented and can be mistaken for distorted chromosomes. FPKM (sequencing fragments per thousand base pairs per million reads) for all chromosomes, normalized to non-significant blood samples. Chromosomes are displayed in rank order according to their GC content, and four different types of samples are depicted. “Significant” and “non-significant” refers to individuals that were, respectively, significant or not in our preliminary test for distorters. The data shows that the sperm samples from significant individuals show a much heavier overrepresentation of GC biased chromosomes than other samples, indicating that the GC bias is the true signal detected in early tests. Our test has now been amended to control for the interaction of sequencing sample and chromosome GC content. “1000G” refers to blood samples sequenced as part of the 1000 genomes project.

**Supplementary Figure 7.**
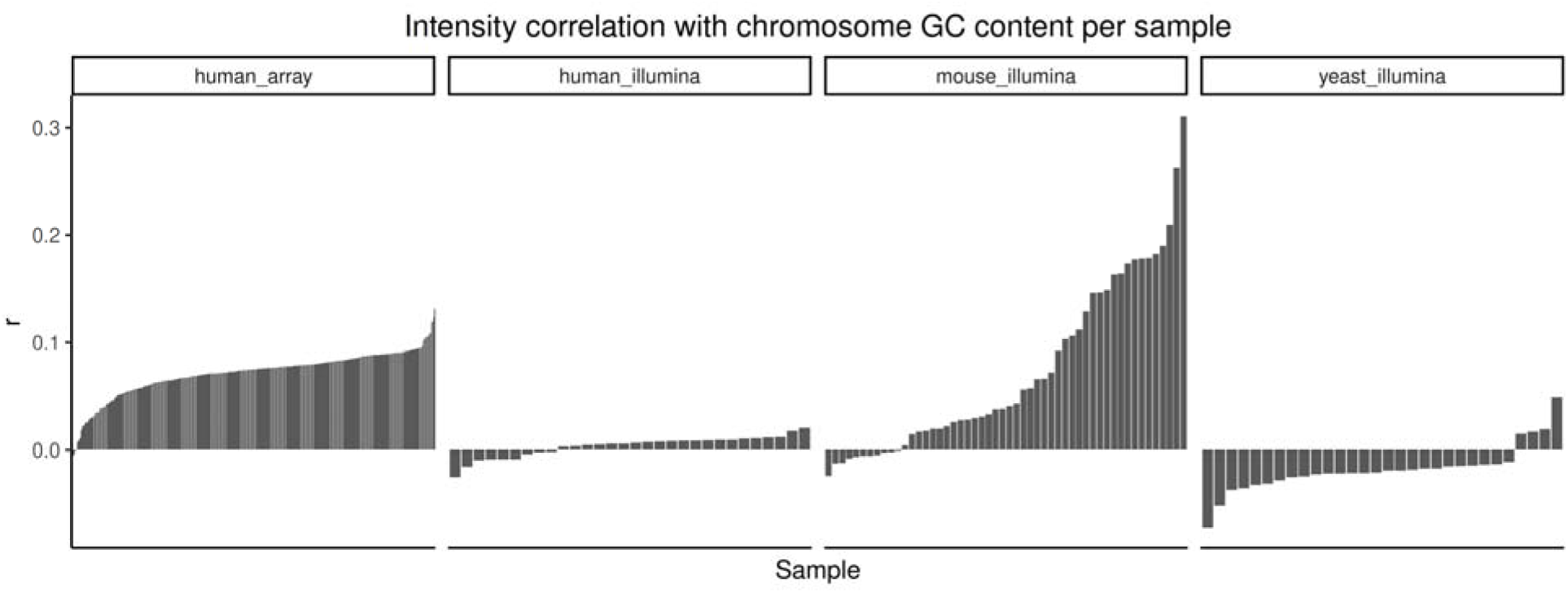
In some DNA samples, DNA representation is correlated with chromosome GC content, leading to false positive signals of distortion. Genotyped samples are plotted on the X axis, and r values representing the correlation between representation at a locus and GC content of that locus’ chromosome are plotted on the Y axis. Here, a positive r value indicates a positive correlation between representation and chromosome GC content. In the case of Illumina sequencing, representation is the coverage at a locus, while in the case of array genotyping, representation is the sum of the two probe intensities for a locus. The four datasets shown here are array genotyping of human DNA (from this study), Illumina sequencing of human DNA (from this study), Illumina sequencing of mouse DNA (Keane et al. 2011, Doran et al. 2016), and Illumina sequencing of yeast DNA (Basile et al. 2021). Here, the human array data and the mouse Illumina data show the largest variation in correlation with chromosome GC.

**Supplementary figure 8.**
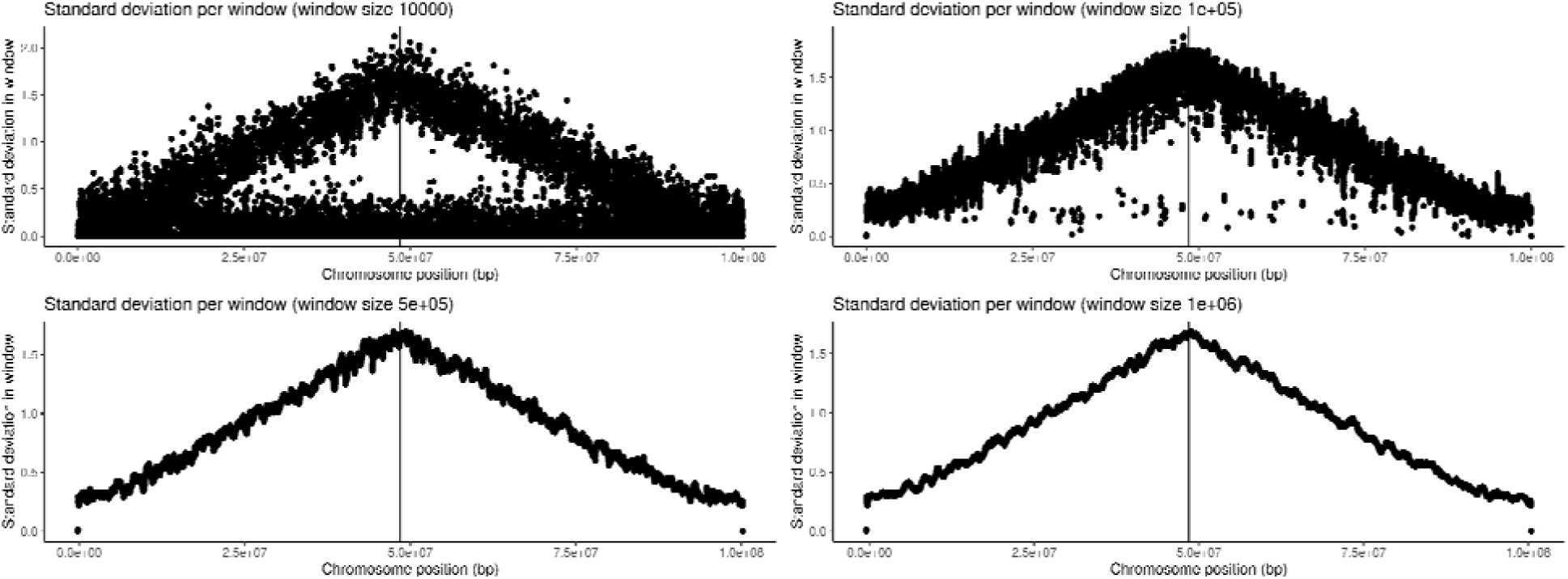
Distortionfinder can detect the position of distorters to within 1Mb using 50X of Illumina sequencing. A simulated distorter detected with distortionfinder is difficult to localize with small windows due to noise (top left), but as window size increases, the true distorter (black line) is retained in the most distorted window (bottom right). The position on the 100Mb simulated chromosome is on the X axis, and the standard deviation of allele frequency is on the Y axis. The standard deviation here is equivalent to the f-statistic used to determine the probability that a chromosome carries a distorter and should be highest in the window containing the distorter. Notably, standard deviation is generally high when near the distorter and decays with distance from the distorter, but in the small-window analysis, there is a second class of windows with low standard deviations. These are windows that contain only a few SNPs, all of which are distorted in the same direction, preventing the variance analysis used here.

**Supplementary figure 9.**
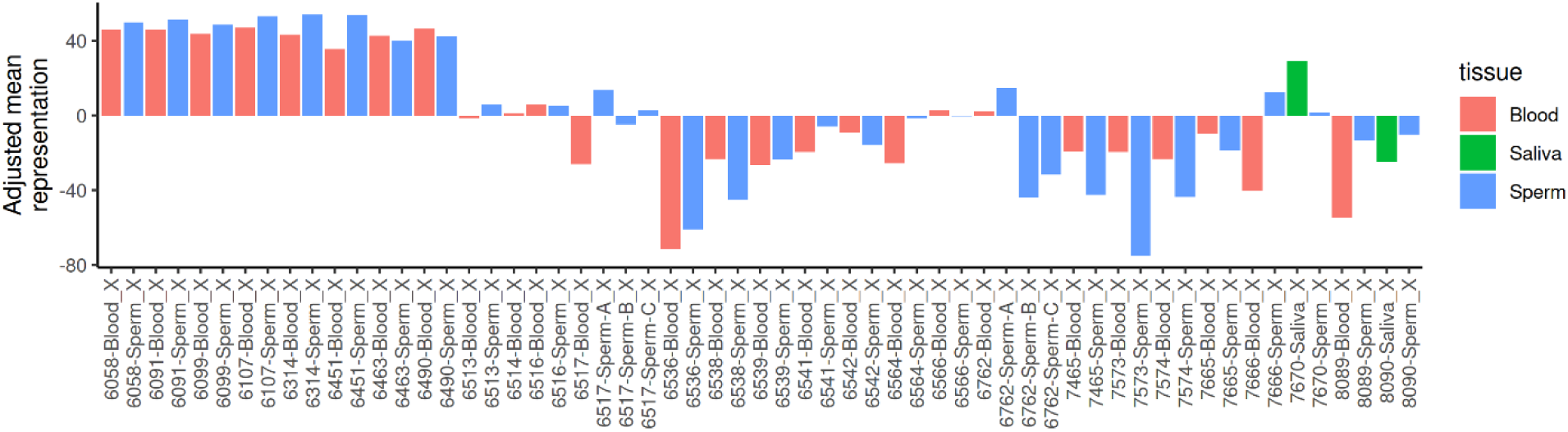
No evidence of sex chromosome distortion in high-coverage Illumina-sequenced samples. We ran our analysis pipeline for differential chromosome coverage with GC correlation correction and found that sperm samples varied within the bounds set by blood samples. Here, we plot the relative *X*-chromosome representation for each sample, colored by the tissue type.

**Supplementary figure 10.**
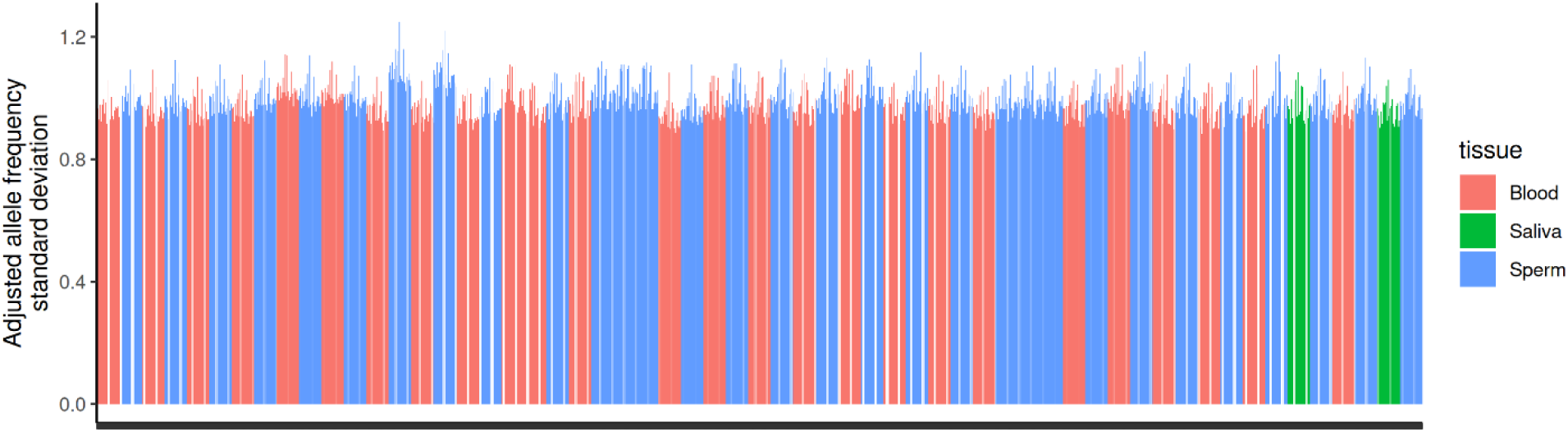
No evidence of autosomal distortion in high-coverage Illumina-sequenced samples. We ran our analysis pipeline for allele frequency variance and found that sperm samples varied within the bounds set by blood samples. Here, we plot the difference in standard deviation for each chromosome. Chromosomes 1-22 are plotted in order for each sample; *X*, *Y*, and the mitochondrial genome are not plotted as they should not be heterozygous in males.

**Supplementary figure 11.**
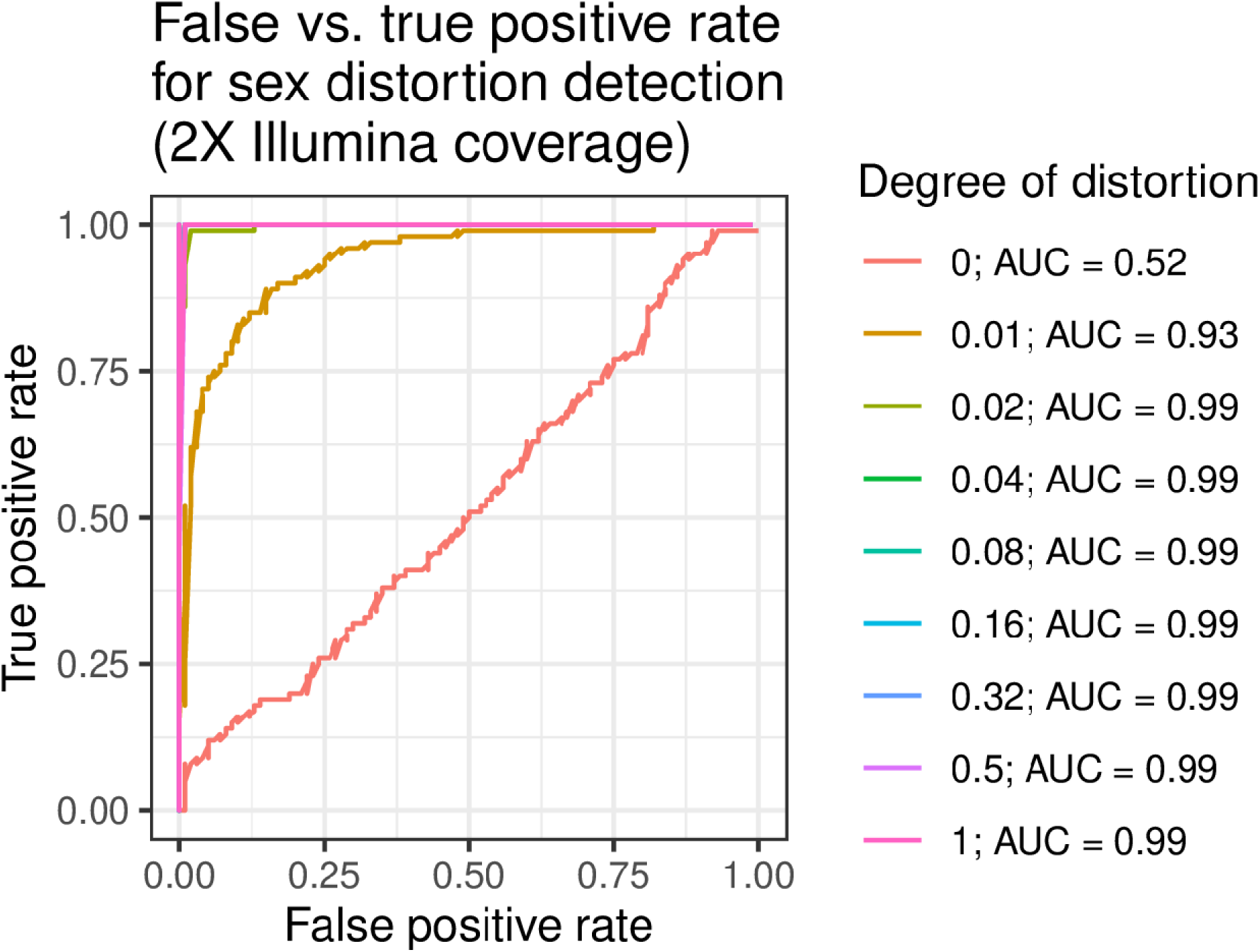
Simulations show high power to detect sex distorters even with low-coverage (2X) Illumina sequencing. A ROC curve comparing true and false positive rate in simulated sex distorters. We simulated a matched *X*-chromosome and autosome 100 times for each degree of distortion with Poisson-distributed coverage counts at SNP that are uniformly distributed across the genome. The statistic used for determining true and false positives was the mean of coverage residuals produced by distortionfinder. Here, a degree of distortion of 0.01 indicates that the *X*-chromosome should have 1% higher coverage than the corresponding simulated autosome. AUC is the area under the curve, with 1.0 indicating perfect detection and 0.5 indicating no better than a coin flip.

**Supplementary figure 12.**
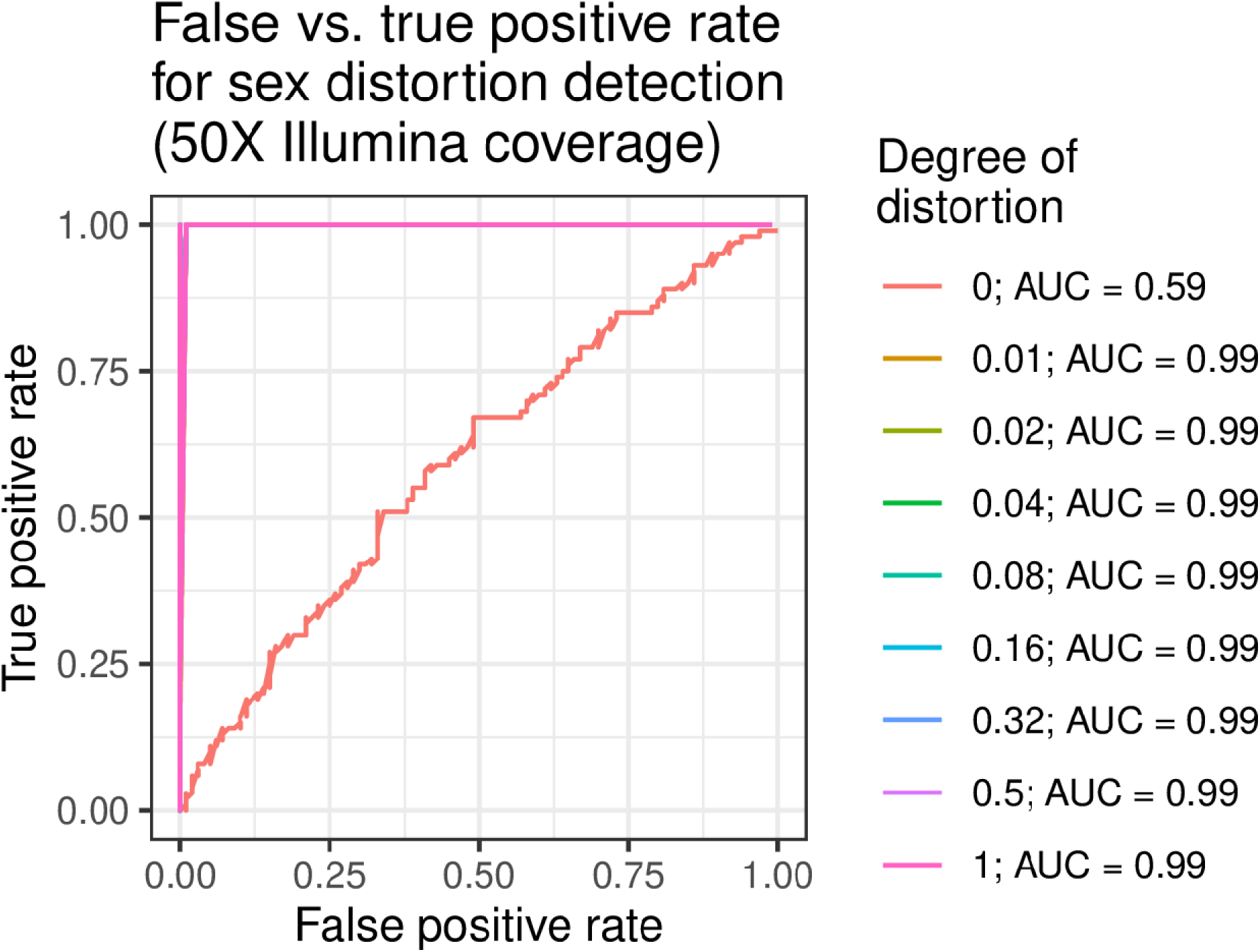
Simulations show high power to detect sex distorters even with low-coverage (2X) Illumina sequencing. A ROC curve comparing true and false positive rate in simulated sex distorters. We simulated a matched *X*-chromosome and autosome 100 times for each degree of distortion with Poisson-distributed coverage counts at SNP that are uniformly distributed across the genome. The statistic used for determining true and false positives was the mean of coverage residuals produced by distortionfinder. Here, a degree of distortion of 0.01 indicates that the *X*-chromosome should have 1% higher coverage than the corresponding simulated autosome. AUC is the area under the curve, with 1.0 indicating perfect detection and 0.5 indicating no better than a coin flip.

**Supplemental figure 13.**
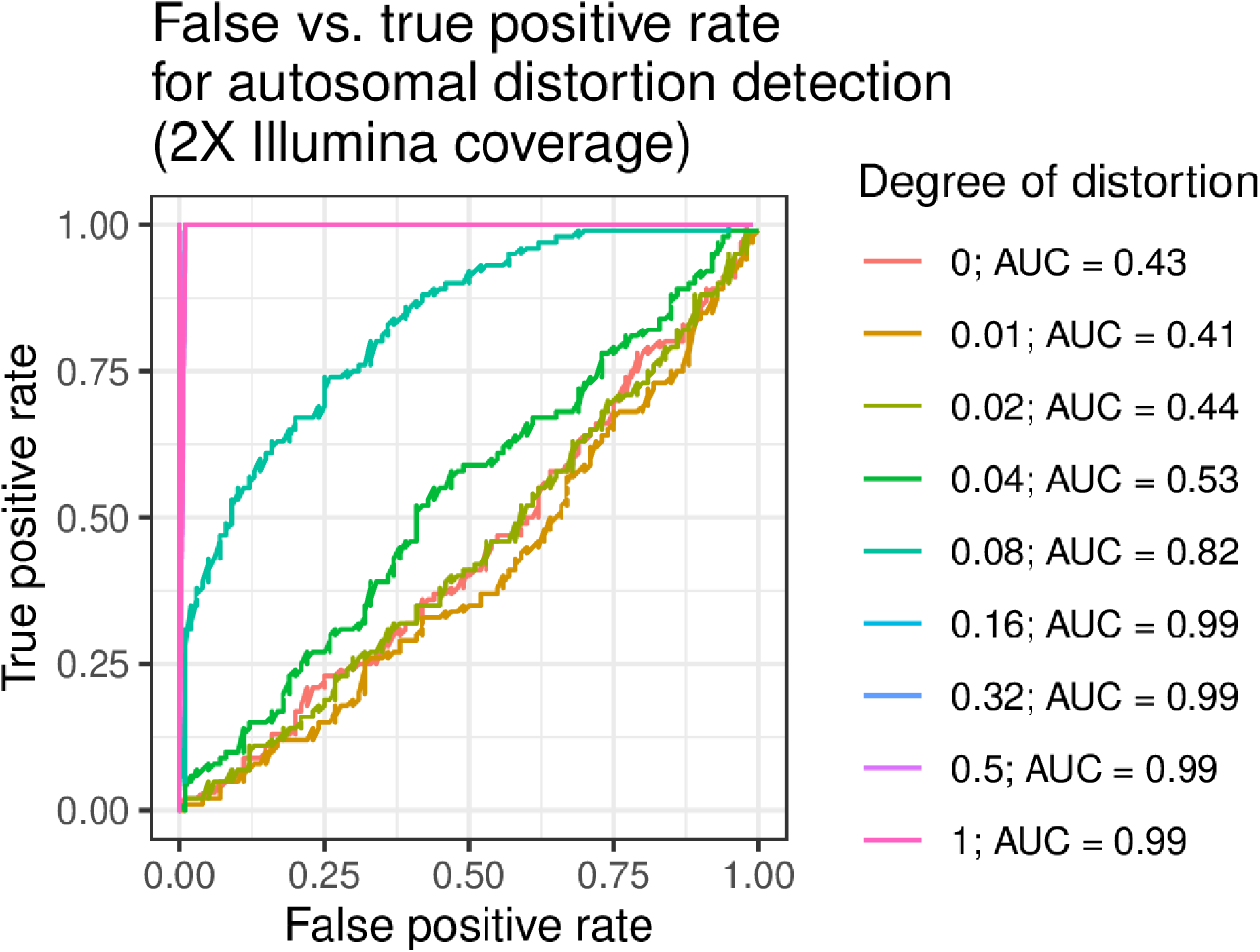
Simulations show moderate power to detect autosomal distorters with low-coverage (2X) Illumina sequencing. A ROC curve comparing true and false positive rate in simulated autosomal distorters. We simulated a matched *X*-chromosome and autosome 100 times for each degree of distortion with binomially distributed allele counts at SNP that are uniformly distributed across the genome. The statistic used for determining true and false positives was the standard deviation of allele frequency residuals produced by distortionfinder. Here, a degree of distortion of 0.01 indicates that the distorting chromosome should have allele frequencies of 49% and 50% rather than 50-50. AUC is the area under the curve, with 1.0 indicating perfect detection and 0.5 indicating no better than a coin flip.

**Supplemental figure 14.**
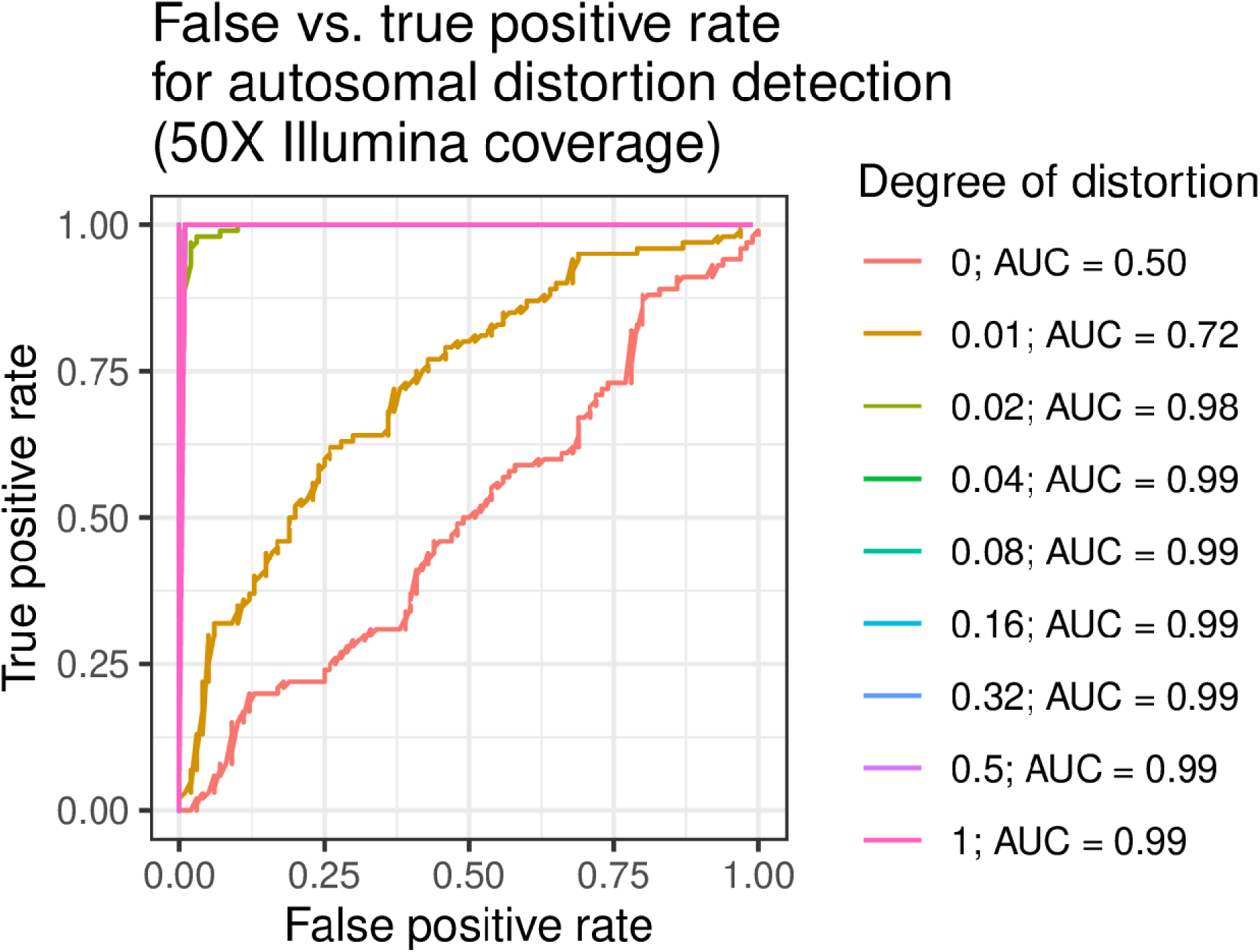
Simulations show moderate power to detect autosomal distorters with high-coverage (50X) Illumina sequencing. A ROC curve comparing true and false positive rate in simulated autosomal distorters. We simulated a matched *X*-chromosome and autosome 100 times for each degree of distortion with binomially distributed allele counts at SNP that are uniformly distributed across the genome. The statistic used for determining true and false positives was the standard deviation of allele frequency residuals produced by distortionfinder. Here, a degree of distortion of 0.01 indicates that the distorting chromosome should have allele frequencies of 49% and 50% rather than 50-50. AUC is the area under the curve, with 1.0 indicating perfect detection and 0.5 indicating no better than a coin flip.

**Supplementary figure 15.**
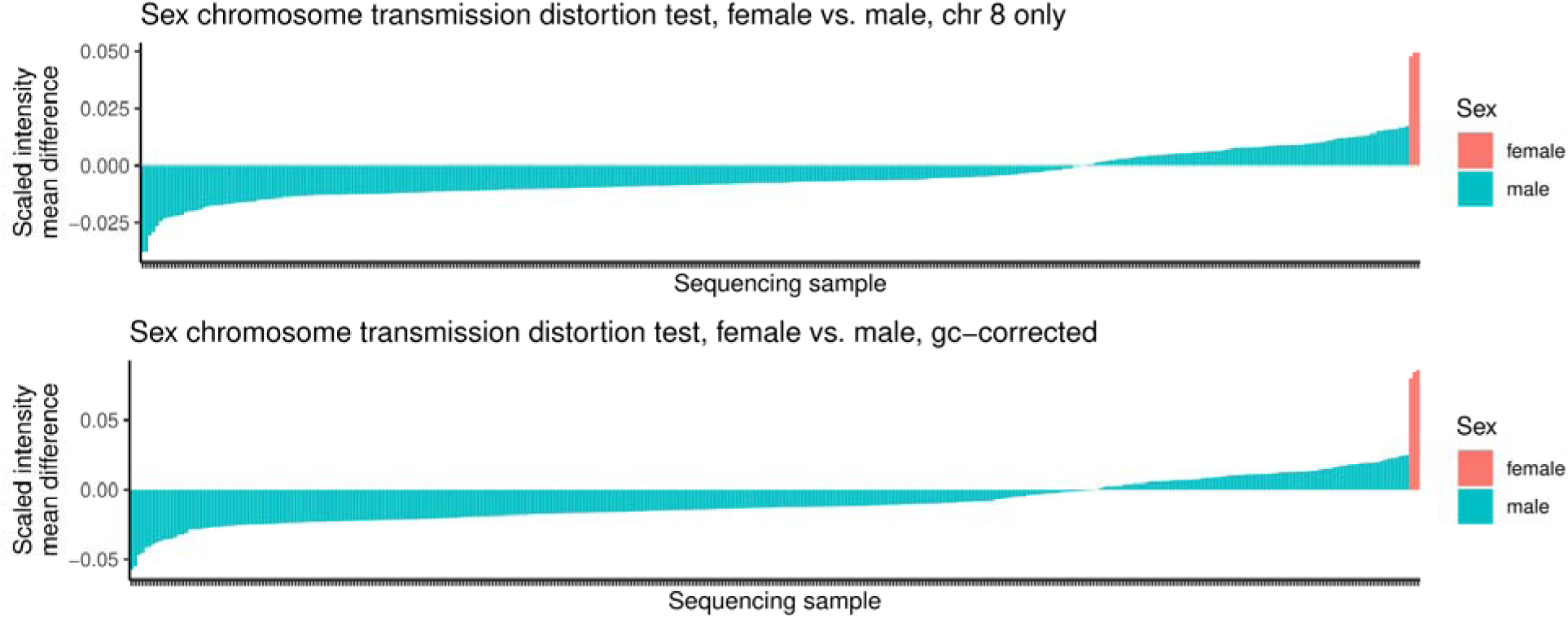
Alternative methods for correcting GC content do not dramatically change the outcome. To test whether our GC bias correction approach was biased or sensitive to small changes in data, we also corrected GC bias using a more simplistic approach. We identified the chromosome with GC bias most similar to the *X*-chromosome, chromosome 8, and ran our test for *X* vs. autosome representation against only this chromosome, without further GC bias correction. The chromosome 8 analysis (top) produced a nearly identical result to the whole-genome analysis (bottom) in terms of distribution of scaled intensity mean difference. The two analyses were highly correlated (r = 0.84), though they were significantly different by a t-test (p = 3.0e-11). Compare to supplementary figure 4.

**Supplementary figure 16.**
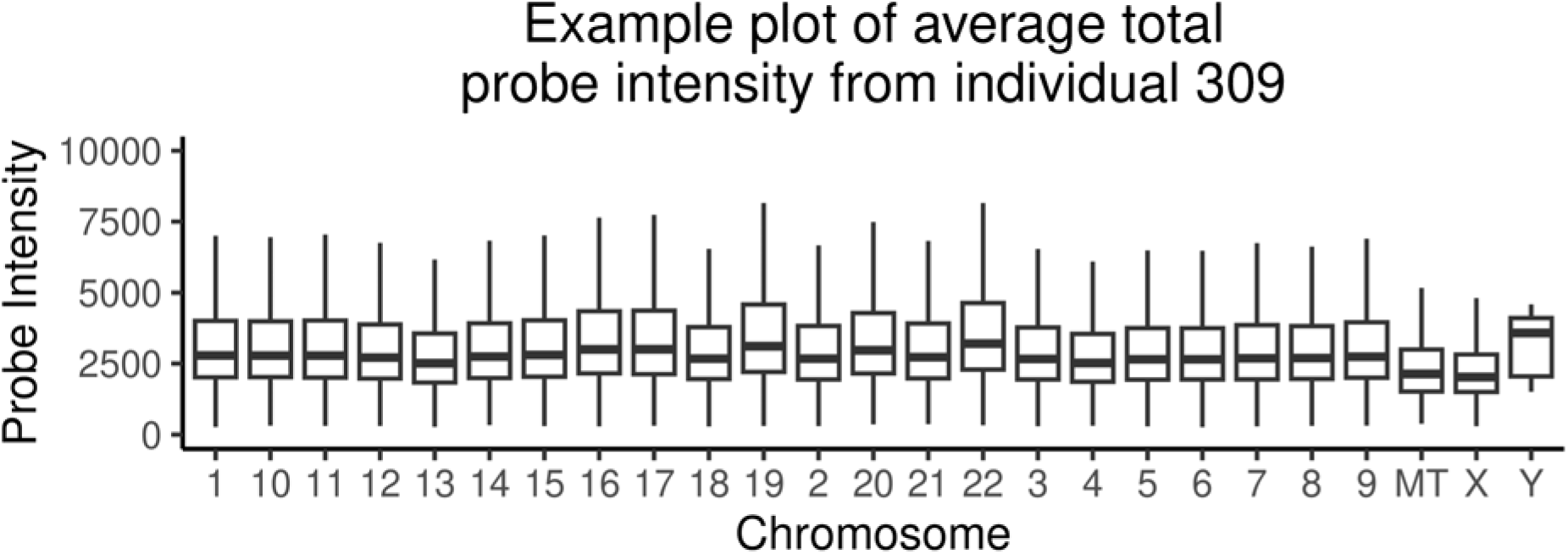
Probe intensity is lower on the *X*-chromosome because males only have one *X*. The average genotyping array probe intensity across each chromosome of a random blood sample. The intensity on the *X*-chromosome is lower than other chromosomes because males have only one *X*-chromosome. The *Y*-chromosome should also have reduced average probe intensities, but intensity values from it are unreliable due to the small number of *Y*-chromosome probes. We test for sex chromosome distorters by comparing the intensity of *X* chromosome probes to the intensity of autosomal probes.

## References

Alcaide, Miguel, Airam Rodríguez, Juan José Negro, and David Serrano. 2012. “Male Transmission Ratio Distortion Supports MHC-Linked Cryptic Female Choice in the Lesser Kestrel (Aves: Falconidae).” Behavioral Ecology and Sociobiology 66 (11): 1467–73.

Arlt, Martin F., Alyssa N. Kruger, Callie M. Swanepoel, and Jacob L. Mueller. 2025. “Reenacting a Mouse Genetic Evolutionary Arms Race in Yeast Reveals That SLXL1/SLX Compete with SLY1/2 for Binding to Spindlins.” Proceedings of the National Academy of Sciences of the United States of America 122 (7): e2421446122.

Auton, Adam, Gonçalo R. Abecasis, David M. Altshuler, et al. 2015. “A Global Reference for Human Genetic Variation.” Nature 526 (7571): 68–74.

Baird, Stuart J. E., Zuzana Hiadlovská, Kristina Daniszová, Jaroslav Piálek, and Miloš Macholán. 2023. “A Gene Copy Number Arms Race in Action: X,Y-Chromosome Transmission Distortion across a Species Barrier.” Evolution; International Journal of Organic Evolution 77 (6): 1330–40.

Baldwin-Brown, James, Lauren Hulse, Sabin Nepal, et al. 2026. “A Sperm Racetrack to Separate Sperm by Swim Speed.” Lab on a Chip 26 (16): 4533–43.

Basile, Arianna, Fabio De Pascale, Federico Bianca, et al. 2021. “Large-Scale Sequencing and Comparative Analysis of Oenological Saccharomyces Cerevisiae Strains Supported by Nanopore Refinement of Key Genomes.” Food Microbiology 97 (103753): 103753.

Behera, Sairam, Severine Catreux, Massimiliano Rossi, et al. 2025. “Comprehensive Genome Analysis and Variant Detection at Scale Using DRAGEN.” Nature Biotechnology 43 (7): 1177–91.

Bell, Avery Davis, Curtis J. Mello, James Nemesh, Sara A. Brumbaugh, Alec Wysoker, and Steven A. McCarroll. 2020. “Insights into Variation in Meiosis from 31,228 Human Sperm Genomes.” Nature 583 (7815): 259–64.

Bolger, Anthony M., Marc Lohse, and Bjoern Usadel. 2014. “Trimmomatic: A Flexible Trimmer for Illumina Sequence Data.” Bioinformatics 30 (15): 2114–20.

Braden, A. W. 1958. “Influence of Time of Mating on the Segregation Ratio of Alleles at the T Locus in the House Mouse.” Nature 181 (4611): 786–87.

Breuss, Martin W., Danny Antaki, Renee D. George, et al. 2020. “Autism Risk in Offspring Can Be Assessed through Quantification of Male Sperm Mosaicism.” Nature Medicine 26 (1): 143–50.

Burt, Austin, and Robert L. Trivers. 2006. Genes in Conflict: The Biology of Selfish Genetic Elements. Belknap Press. 10.4159/9780674029118.

Campbell, Polly, and Louise D. Heitzmann. 2025. “Sex Ratio Drive in Mice: A Binding Competition between Sex-Linked Genes.” Proceedings of the National Academy of Sciences of the United States of America 122 (10): e2501248122.

Carioscia, Sara A., Kathryn J. Weaver, Andrew N. Bortvin, et al. 2022. “A Method for Low-Coverage Single-Gamete Sequence Analysis Demonstrates Adherence to Mendel’s First Law across a Large Sample of Human Sperm.” eLife 11 (e76383): e76383.

Carvalho, A. B., and S. C. Vaz. 1999. “Are Drosophila SR Drive Chromosomes Always Balanced?” Heredity 83 (Pt 3) (3): 221–28.

Chanter, D. O., and D. F. Owen. 1972. “The Inheritance and Population Genetics of Sex Ratio in the Butterfly Acraea Encedon.” Journal of Zoology 166 (3): 363–83.

Charlesworth, Brian, and Daniel L. Hartl. 1978. “Population Dynamics of the Segregation Distorter Polymorphism of Drosophila Melanogaster.” Genetics 89 (1): 171–92.

Cho, Brenda S., Timothy G. Schuster, Xiaoyue Zhu, David Chang, Gary D. Smith, and Shuichi Takayama. 2003. “Passively Driven Integrated Microfluidic System for Separation of Motile Sperm.” Analytical Chemistry 75 (7): 1671–75.

Cocquet, Julie, Peter J. I. Ellis, Shantha K. Mahadevaiah, Nabeel A. Affara, Daniel Vaiman, and Paul S. Burgoyne. 2012. “A Genetic Basis for a Postmeiotic X versus Y Chromosome Intragenomic Conflict in the Mouse.” PLoS Genetics 8 (9): e1002900.

Cooper, Jacob C., Christopher J. Leonard, Brent S. Pedersen, et al. 2019. “Endless Conflicts: Detecting Molecular Arms Races in Mammalian Genomes.” bioRxiv, June 28, 685321.

Corbett-Detig, Russell, Emily Jacobs-Palmer, Daniel Hartl, and Hopi Hoekstra. 2015. “Direct Gamete Sequencing Reveals No Evidence for Segregation Distortion in House Mouse Hybrids.” PloS One 10 (6): e0131933.

Corbett-Detig, Russell, Paloma Medina, Hélène Frérot, Christelle Blassiau, and Vincent Castric. 2019. “Bulk Pollen Sequencing Reveals Rapid Evolution of Segregation Distortion in the Male Germline of Arabidopsis Hybrids.” Evolution Letters 3 (1): 93–103.

Doran, Anthony G., Kim Wong, Jonathan Flint, David J. Adams, Kent W. Hunter, and Thomas M. Keane. 2016. “Deep Genome Sequencing and Variation Analysis of 13 Inbred Mouse Strains Defines Candidate Phenotypic Alleles, Private Variation and Homozygous Truncating Mutations.” Genome Biology 17 (1): 167.

Erickson, R. P. 1973. “Haploid Gene Expresion versus Meiotic Drive: The Relevance of Intercellular Bridges during Spermatogenesis.” Nature: New Biology 243 (128): 210–12.

Fishman, Lila, Jan Aagaard, and John C. Tuthill. 2008. “Toward the Evolutionary Genomics of Gametophytic Divergence: Patterns of Transmission Ratio Distortion in Monkeyflower (Mimulus) Hybrids Reveal a Complex Genetic Basis for Conspecific Pollen Precedence.” Evolution; International Journal of Organic Evolution 62 (12): 2958–70.

Fredga, Karl, Alfred Gropp, Heinz Winking, and Fritz Frank. 1977. “A Hypothesis Explaining the Exceptional Sex Ratio in the Wood Lemming (Myopus Schisticolor).” Hereditas 85 (1): 101–4.

Fuller, Zachary L., Spencer A. Koury, Nitin Phadnis, and Stephen W. Schaeffer. 2019. “How Chromosomal Rearrangements Shape Adaptation and Speciation: Case Studies in Drosophila Pseudoobscura and Its Sibling Species Drosophila Persimilis.” Molecular Ecology 28 (6): 1283–301.

Gupta, Surabhi, and Anand Kumar. 2017. “The Human Semen.” In Basics of Human Andrology. Springer Singapore.

Hall, David W. 2004. “Meiotic Drive and Sex Chromosome Cycling.” Evolution; International Journal of Organic Evolution 58 (5): 925–31.

Hallast, Pille, Anastasia Agdzhoyan, Oleg Balanovsky, Yali Xue, and Chris Tyler-Smith. 2021. “A Southeast Asian Origin for Present-Day Non-African Human Y Chromosomes.” Human Genetics 140 (2): 299–307.

Hawley, R. S. 2001. “Altered Nuclear Transport and the Most Selfish of Genes.” Developmental Cell 1 (3): 311–13.

Hickey, William A., and George B. Craig. 1966. “Genetic Distortion of Sex Ratio in a Mosquito, AEDES AEGYPTI.” Genetics 53 (6): 1177–96.

Huang, Hong-Yuan, Tsung-Lin Wu, Hung-Ru Huang, et al. 2014. “Isolation of Motile Spermatozoa with a Microfluidic Chip Having a Surface-Modified Microchannel.” Journal of Laboratory Automation 19 (1): 91–99.

Jaenike, John. 2001. “Sex Chromosome Meiotic Drive.” Annual Review of Ecology and Systematics 32 (1): 25–49.

Jafek, Alex, Haidong Feng, Hayden Brady, et al. 2020. “An Automated Instrument for Intrauterine Insemination Sperm Preparation.” Scientific Reports 10 (1): 21385.

Katz, D. F., R. P. Erickson, and M. Nathanson. 1979. “Beat Frequency Is Bimodally Distributed in Spermatozoa from T/T12 Mice.” The Journal of Experimental Zoology 210 (3): 529–35.

Keane, Thomas M., Leo Goodstadt, Petr Danecek, et al. 2011. “Mouse Genomic Variation and Its Effect on Phenotypes and Gene Regulation.” Nature 477 (7364): 289–94.

Knowlton, Stephanie M., Magesh Sadasivam, and Savas Tasoglu. 2015. “Microfluidics for Sperm Research.” Trends in Biotechnology 33 (4): 221–29.

Kozielska, M., F. J. Weissing, L. W. Beukeboom, and I. Pen. 2009. “Segregation Distortion and the Evolution of Sex-Determining Mechanisms.” Heredity 104 (1): 100–112.

Larner, William, Tom Price, Luke Holman, and Nina Wedell. 2019. “An X-Linked Meiotic Drive Allele Has Strong, Recessive Fitness Costs in Female Drosophila Pseudoobscura.” Proceedings. Biological Sciences 286 (1916): 20192038.

Larracuente, Amanda M., and Daven C. Presgraves. 2012. “The Selfish Segregation Distorter Gene Complex of Drosophila Melanogaster.” Genetics 192 (1): 33–53.

Li, Heng, and Richard Durbin. 2009. “Fast and Accurate Short Read Alignment with Burrows-Wheeler Transform.” Bioinformatics (Oxford, England) 25 (14): 1754–60.

Lindholm, Anna K., Kelly A. Dyer, Renée C. Firman, et al. 2016. “The Ecology and Evolutionary Dynamics of Meiotic Drive.” Trends in Ecology & Evolution 31 (4): 315–26.

Lyon, Mary F. 2003. “Transmission Ratio Distortion in Mice.” Annual Review of Genetics 37: 393–408.

Lyttle, Terrence W. 1991. “Segregation Distorters.” Annual Review of Genetics 25 (1): 511–81.

Mardis, Elaine, and W. Richard McCombie. 2017. “Library Quantification: Fluorometric Quantitation of Double-Stranded or Single-Stranded DNA Samples Using the Qubit System.” Cold Spring Harbor Protocols 2017 (6): db.prot094730.

Matsuda, Emiko, Rie Sugioka-Sugiyama, Takeshi Mizuguchi, Sameet Mehta, Bowen Cui, and Shiv I. S. Grewal. 2011. “A Homolog of Male Sex-Determining Factor SRY Cooperates with a Transposon-Derived CENP-B Protein to Control Sex-Specific Directed Recombination.” Proceedings of the National Academy of Sciences, October 28, 201109988.

Meyer, Wynn K., Barbara Arbeithuber, Carole Ober, et al. 2012. “Evaluating the Evidence for Transmission Distortion in Human Pedigrees.” Genetics 191 (1): 215–32.

Novitski, E., W. J. Peacock, and J. Engel. 1965. “Cytological Basis of ‘Sex Ratio’ in Drosophila Pseudoobscura.” Science (New York, N.Y.) 148 (3669): 516–17.

Olds-Clarke, P., and J. E. Carey. 1978. “Rate of Egg Penetration in Vitro Accelerated by T/t Locus in the Mouse.” The Journal of Experimental Zoology 206 (3): 323–31.

Owen, D. F. 1974. “Seasonal Change in Sex Ratio in Acraea Quirina (F.) (Lep. Nymphalidae), and Notes on the Factors Causing Distortions of the Sex Ratio in Butterflies.” Insect Systematics & Evolution 5 (2): 110–14.

Policansky, D., and J. Ellison. 1970. “‘Sex Ratio’ in Drosophila Pseudoobscura: Spermiogenic Failure.” Science (New York, N.Y.) 169 (3948): 888–89.

R Core Team. 2020. R: A Language and Environment for Statistical Computing. R Foundation for Statistical Computing.

Samuel, Raheel, Haidong Feng, Alex Jafek, Dillon Despain, Timothy Jenkins, and Bruce Gale. 2018. “Microfluidic-Based Sperm Sorting & Analysis for Treatment of Male Infertility.” Translational Andrology and Urology 7 (Suppl 3): S336–47.

Sandler, L., and Kent Golic. 1985. “Segregation Distortion in Drosophila.” Trends in Genetics: TIG 1 (January): 181–85.

Sandler, L., Yuichiro Hiraizumi, and Iris Sandler. 1959. “Meiotic Drive in Natural Populations of Drosophila Melanogaster. I. the Cytogenetic Basis of Segregation-Distortion.” Genetics 44 (2): 233–50.

Sandler, L., and E. Novitski. 1957. “Meiotic Drive as an Evolutionary Force.” The American Naturalist 91 (857): 105–10.

Sarbandi, Iman Ramazani, Ali Lesani, Mahdi Moghimi Zand, and Reza Nosrati. 2021. “Rheotaxis-Based Sperm Separation Using a Biomimicry Microfluidic Device.” Scientific Reports 11 (1): 18327.

Sharma, Sandhya, Md Alamgir Kabir, and Waseem Asghar. 2022. “Selection of Healthy Sperm Based on Positive Rheotaxis Using a Microfluidic Device.” The Analyst 147 (8): 1589–97.

Skov, Laurits, Moisès Coll Macià, Elise Anne Lucotte, et al. 2023. “Extraordinary Selection on the Human X Chromosome Associated with Archaic Admixture.” Cell Genomics 3 (3): 100274.

Smith, D. a. S. 1975. “All-Female Broods in the Polymorphic Butterfly *Danaus Chrysippus* L. and Their Ecological Significance.” Heredity 34 (3): 363–71.

Student. 1908. “The Probable Error of a Mean.” Biometrika 6 (1): 1.

Sturtevant, A. H., and Th Dobzhansky. 1936. “Geographical Distribution and Cytology of ‘Sex Ratio’ in Drosophila Pseudoobscura and Related Species.” Genetics 21 (4): 473–90.

Turner, Barbara C., and David D. Perkins. 1979. “Spore Killer, a Chromosomal Factor in Neurospora That Kills Meiotic Products Not Containing It.” Genetics 93 (3): 587–606.

Van der Auwera, Geraldine A., Mauricio O. Carneiro, Christopher Hartl, et al. 2013. “From FastQ Data to High-Confidence Variant Calls: The Genome Analysis Toolkit Best Practices Pipeline.” Current Protocols in Bioinformatics / Editoral Board, Andreas D. Baxevanis … [et Al.] 43 (1): 11.10.1–11.10.33.

Wang, Siwen, Bernard A. Rosner, Hongyan Huang, et al. 2025. “Is Sex at Birth a Biological Coin Toss? Insights from a Longitudinal and GWAS Analysis.” Science Advances 11 (29): eadu7402.

Yang, Xiaoxu, Martin W. Breuss, Xin Xu, et al. 2021. “Developmental and Temporal Characteristics of Clonal Sperm Mosaicism.” Cell 184 (18): 4772–4783.e15.

Yang, Xiaoxu, Martin Breuss, Xin Xu, et al. 2020. “Temporal Stability of Human Sperm Mosaic Mutations Results in Life-Long Threat of Transmission to Offspring.” In bioRxiv. bioRxiv. 10.1101/2020.10.14.339796.

Yang, Xiaoxu, Xin Xu, Martin W. Breuss, et al. 2023. “Control-Independent Mosaic Single Nucleotide Variant Detection with DeepMosaic.” Nature Biotechnology 41 (6): 870–77.

Zietsch, Brendan P., Hasse Walum, Paul Lichtenstein, Karin J. H. Verweij, and Ralf Kuja-Halkola. 2020. “No Genetic Contribution to Variation in Human Offspring Sex Ratio: A Total Population Study of 4.7 Million Births.” Proceedings of the Royal Society B: Biological Sciences 287 (1921): 20192849.

Zöllner, Sebastian, Xiaoquan Wen, Neil A. Hanchard, Mark A. Herbert, Carole Ober, and Jonathan K. Pritchard. 2004. “Evidence for Extensive Transmission Distortion in the Human Genome.” American Journal of Human Genetics 74 (1): 62–72.

